# Liposomic boundary lubrication reverses acute mechanosensitive pathways in a transcriptional study on cartilage following joint destabilization in vivo

**DOI:** 10.64898/2026.12.10.772823

**Authors:** Linyi Zhu, Jadwiga Miotla Zarebska, Evgenia Mitsou, Jacob Klein, Tonia L Vincent

## Abstract

Joint lubrication maintains the ultra-low friction of articular surfaces and limits excessive mechanical shear stress on chondrocytes, the primary cells of cartilage, during daily joint loading and articulation. Post-traumatic osteoarthritis (OA) is initiated by altered joint mechanics, and can be modelled in the mouse following destabilization of the medial meniscus (DMM). Restoring lubrication has emerged as a biomaterial-based strategy to modify the joint mechanical environment, yet its effects on the earliest transcriptional responses of articular cartilage remain unclear. Here, we investigated whether intra-articular administration of a **P**oly(2-**M**ethacryloyloxyethyl phosphorylcholine)-functionalized **H**ydrogenated soy phosphatidylcholine (pMH) lubricant modulates acute gene regulation in cartilage following DMM. pMH or phosphate-buffered saline (PBS, as control) was injected two days before surgery and immediately after DMM or sham surgery. Articular cartilage was micro-dissected 6 h post DMM and subjected to RNA sequencing, followed by and gene enrichment analysis.

DMM induced broad transcriptional changes in cartilage while Hallmark analysis showed activation of inflammatory, tissue-remodelling, metabolic, and cellular-stress pathways, together with suppression of cell-cycle pathways. Inclusion of pMH led to reversal of several DMM-responsive genes and pathways. Reanalysis of a published dataset on laminar-shear flow stimulated endothelial cells demonstrated a positive correlation with pMH-dependent DMM-enriched (DMM-PBS) pathways. These findings reveal the mechanosensitive biology of the articular cartilage after joint destabilisation and the extent to which pMH lubrication is able to influence it. It reveals shear-induced pathways common to different tissues and highlights the potential impact of pMH in suppressing disease relevant pathways following joint destabilisation.

## 1. Introduction

Articular cartilage is the connective tissue that covers the ends of long bones within synovial joints, mediating their contact during loading and articulation. In healthy joints, cartilage surfaces operate under near-frictionless conditions during joint movement, despite experiencing repetitive and substantial mechanical load [1, 2]. This function depends on the effective lubrication of the articular surface by synovial fluid and especially by cartilage-associated boundary layers [3, 4]. In healthy cartilage [5], boundary lubrication at the cartilage–synovial fluid interface is mediated by surface-active molecules, including hyaluronic acid, proteoglycan 4 (PRG4/lubricin) and surface-active phospholipids [1, 4]. The synergistic interplay of these molecules reduces friction and thus protects the tissue from shear stress [3, 6, 7]. Effective biolubrication is therefore critical for maintaining an appropriate mechanical microenvironment for chondrocytes, particularly those located in the superficial zone of articular cartilage [8, 9].

Mechanical injury is a major risk factor for osteoarthritis (OA), the most prevalent degenerative joint disorder. Under physiological conditions, mechanical signals support chondrocyte mechanoadaptation and maintenance of cartilage matrix homeostasis [10, 11]. However, joint injury, instability, excessive mechanical loading, and progressive cartilage degeneration can disrupt normal lubrication and alter joint biomechanics, leading to increased articular friction and mechanical stress [12, 13]. These abnormal mechanical loads, including in particular increased shear stresses, activate mechanosensitive signalling pathways in chondrocytes [10, 14, 15] and promote inflammatory and catabolic gene expression including induction of matrix metalloproteinases, pain sensitisers such as nerve growth factor (NGF) and inflammatory cytokines [16–19]. These factors are linked to pathogenic drivers of disease by contributing to structural and symptomatic disease.

Surgical destabilisation of the medial meniscus (DMM) is widely used to study post-traumatic OA [20]. DMM destabilises the medial compartment of the mouse knee and alters the distribution of load across the articular surfaces. This model reproduces key features of OA, including progressive cartilage erosion, osteophyte formation and low-grade inflammation with thickening of the synovium. Importantly, DMM also provides a platform to investigate the earliest mechanosensitive responses after joint destabilisation [21]. Previous studies have shown that inflammatory and matrix-degrading genes, including *Il1b*, *Ccl2*, *Il6*, *Mmp3*, *Adamts4* and *Adamts5*, are induced in the whole joint, including the articular cartilage, within hours of DMM surgery [21]. These early responses are substantially suppressed by joint immobilisation, indicating that they are driven largely by post-surgical joint movement and mechanical load rather than by the surgery itself [21]. Transcriptomic studies at later time points after DMM have further shown that cartilage continues to undergo a dynamic transcriptional changes as OA progresses [21, 22]. Indeed, micro-dissected cartilage analyses at 2, 4 and 8 weeks after DMM identified changes in extracellular matrix organisation, actin cytoskeleton regulation, TGF-β signalling, complement and coagulation pathways, and other cartilage-remodelling programmes [23]. The earliest transcriptional changes (6h) after mechanical destabilisation may be particularly informative for identifying disease-initiating pathways.

Enhancing or recovering of joint lubrication has emerged as a biomaterial-based strategy for modifying the mechanical environment of OA joints. Intra-articular injection of lubricants, including hyaluronic acid-based materials [24], phospholipid liposomes [18, 25, 26], lubricin[27] and other nanomaterials[28], have been developed to reduce friction, protect the cartilage surface, and improve clinical outcomes in OA [29–31]. Recent studies of empty liposome-based lubricants suggest that phosphatidylcholine-containing vesicles can coat cartilage surfaces, reduce friction and wear, and attenuate cartilage degeneration in preclinical OA models [18, 32]. Clinical studies of intra-articular liposome formulations have also reported encouraging safety and symptomatic outcomes in knee OA [25]. However, whether these agents work by modulating the molecular response to mechanical stress remains unclear.

<u>P</u>oly(2-<u>m</u>ethacryloyloxyethyl phosphorylcholine)-functionalized <u>h</u>ydrogenated soy phosphatidylcholine (pMH) liposomal lubricant is of particular interest because phosphorylcholine groups are highly hydrated and can support hydration lubrication at sliding biological interfaces [33]. In our previous proof-of-concept study, intra-articular injection of pMH liposome into DMM-operated mouse joints suppressed the acute induction of select shear-responsive mechanoinflammatory genes, including *Mmp3* and *Il1b* in cartilage [18]. In contrast, *Timp1*, a mechanosensitive gene associated with compression rather than shear stress, was not suppressed by pMH lubricant treatment. RNAscope analysis further showed that the lubricant-suppressed shear-induced genes were mainly expressed in superficial chondrocytes, consistent with the decay of friction-related shear stress with cartilage depth. These findings provided direct evidence that reducing cartilage friction can modulate early inflammatory gene regulation in vivo. However, the aforementioned study focused on a limited panel of selected genes and did not define the complete transcriptional expression regulated by lubrication.

Transcriptomic technologies enable systems-level characterization of tissue responses to provide comprehensive biological regulation. We hypothesized that acute destabilisation of the joint would induce a distinct mechanosensitive transcriptional change in articular cartilage, and a number of these would be changed by pMH via reducing frictional and shear stress on the cartilage. Thus, we investigated the early cartilage transcriptomic response to intra-articular injection of pMH lubricant following DMM in mice compared with injection of a control substance (PBS). We specifically focused on acute post-injury time point, when mechanosensitive changes are highest and before chronic tissue remodelling and secondary degenerative changes occurs. By comparing sham-PBS (hereafter referred to as sham), DMM-PBS and DMM-pMH groups 6 h after surgery, we first defined the acute DMM-induced cartilage transcriptome and then identified genes and pathways whose regulation was reversed by pMH lubrication. We further compared these responses with an independent endothelial laminar shear-flow transcriptomic dataset, which was used to define conserved shear-responsive pathways. We then assessed whether pathways altered by DMM and modulated by pMH in cartilage were enriched for these shear-responsive signatures in the endothelium, thereby testing whether pMH preferentially attenuates conserved mechanosensitive pathways across different tissues. This work thus provides a transcriptome-wide framework for understanding how biomaterial-based joint lubrication modifies mechanically induced molecular changes in cartilage.

## 2. Experimental Section

### 2.1 Materials

Poly(2-methacryloyloxyethyl phosphorylcholine) functionalized hydrogenated soy phosphatidylcholine (HSPC) liposomal lubricant (pMPCylated-HSPC, henceforth ‘pMH’) liposome dispersion (Figure 1A), with a pMPC molecular weight of approximately 2 kDa, were prepared according to previously reported procedures [18, 33]. Briefly, HSPC was purchased from Avanti Polar Lipids (Alabama, USA). The lipids in powder form were dissolved in a chloroform/methanol mixture (1:1, v/v) at an HSPC: DSPE-pMPC molar ratio of 98:2. The organic solvent was evaporated by nitrogen purging, followed by an 8 h vacuum drying. The resulting dry film was hydrated with pre-warmed, at 65 °C, Dulbecco’s phosphate-buffered saline without calcium and magnesium (PBS, Sartorius/Biological Industries, Israel) to a final lipid concentration of 33 mM. Hydration was carried out at 65 °C for 60 min with mild hand agitation at 10-min intervals to ensure homogeneous hydration and to generate multilamellar vesicles (MLVs). To disrupt large aggregates, the MLV suspension was sonicated for 15 min at 65 °C. Vesicle size was then reduced by sequential extrusion through 400 nm and 200 nm polycarbonate membranes (Cytiva, Massachusetts, USA) using a Lipex extruder (Northern Lipids Inc. Canada). Each extrusion step was repeated 12 times at 65 °C to achieve a uniform size distribution. The Pierce™ Chromogenic Endotoxin quant kit (A39552S) and RNAlater stabilization solution (AM7020) were purchased from ThermoFisher Scientific (Waltham, MA, USA). The endotoxin level of the liposome formulation was measured before intra-articular injection into mouse knee joints. RNeasy micro kits (74004) and proteinase K (19131) were obtained from Qiagen (Hilden, Germany).

**Figure 1.**
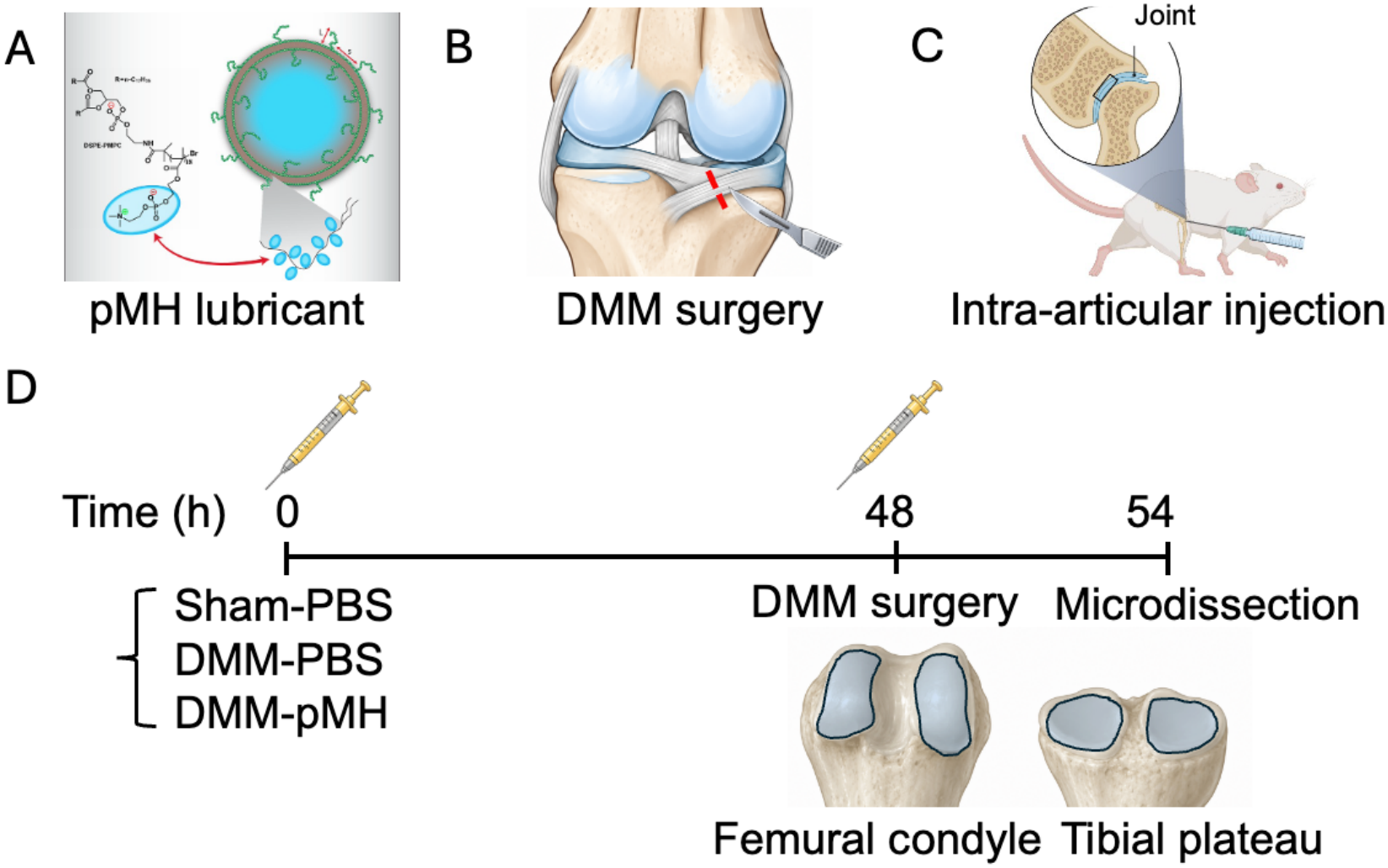
Experiment design. (A) Structure of the pMH lubricant are reprinted with permission from ref [33]. Copyright 2019 American Chemical Society. (B) Surgical transection of MMTL to establish DMM surgery of the mouse knee joint. (C) Intra-articular (IA) injection of pMH or PBS into the right knee joint of mice. (D) Schematic timeline of the experimental procedure: right knee joints were injected with 30 μL of 33 mM pMH or PBS as the vehicle control. 48 h later, DMM or sham surgery was performed, followed by a second IA injection of pMH or PBS. 6 h after surgery, articular cartilage was micro-dissected from the knee joints and immediately preserved in RNAlater. The joint surfaces from which the cartilage was collected are shown.

### 2.2 Animals

All in vivo experiments were performed following ethical and statutory approval in accordance with local policy and under the UK Home Office project licence PPL P7E1A3608, University of Oxford. Nine-week-old male C57BL/6 mice were purchased from Charles River Laboratories (Margate, UK). Mice were kept in an approved animal-care facility and maintained under 12 h light/12 h dark conditions at an ambient temperature of 21°C. Animals were housed four per cage in standard individually ventilated cages and provided with certified mouse diet (RM3; Special Diet Services) and water ad libitum.

For surgery, 11-week-old mice were anaesthetised by inhalation of isoflurane, using 4% for induction and 2% for maintenance in oxygen at 2 L/min. DMM surgery was performed on the right knee as previously described [20]. Briefly, following medial parapatellar arthrotomy and lateral displacement of the patella, the medial meniscotibial ligament (MMTL), which anchors the medial meniscus to the tibial plateau, was identified under microscopic visualization and transected using microsurgical scissors to destabilise the medial meniscus (Figure 1B). Sham-operated mice underwent the same surgical procedure without transection of the MMTL. The joint capsule and skin were subsequently closed with sutures, and mice were allowed to recover under standard housing conditions. All animals received a subcutaneous injection of buprenorphine (Vetergesic; Alstoe Animal Health) peri surgery. All mice were fully mobile 10 minutes after withdrawal of isoflurane. Six hours after DMM, mice were culled by CO_2_, and right knee joints were collected for cartilage micro-dissection.

The first dose of pMH (33 mM, 30 μL) or PBS was administered by intra-articular injection (Figure 1C) into the synovial cavity of the right knee 2 days before DMM or sham surgery. All injections were performed under anesthesia. A second dose of pMH or PBS was administered into the same joint immediately after DMM or sham surgery (Figure 1D).

### 2.3 Micro-dissection of murine articular cartilage

To minimize potential contamination by transcriptional signals from other joint tissues, articular cartilage was carefully isolated by micro-dissection prior to RNA extraction and sequencing. The skin and surrounding musculature of the hind limbs were carefully removed to expose the knee joint. The joint capsule was opened, and the femur and tibia were separated by transecting the surrounding ligaments. Soft tissues, including the meniscus and synovium, were carefully removed to minimize contamination. Articular cartilage from the femoral condyles and tibial plateau (Figure 1D) was then micro-dissected under microscopic visualisation into RNAlater using a scalpel and fine forceps, taking care to avoid inclusion of subchondral bone. Isolated cartilage tissues were immediately snap-frozen in liquid nitrogen and stored at −80 °C until further analysis.

Articular cartilage collected from four individual mouse knee joints was pooled to generate one biological replicate. Four independent biological replicates were generated for each experimental condition, corresponding to 16 mice per group and 48 mice in total. Each mouse contributed to only one pooled biological replicate. The pooled samples, rather than the individual mice, were treated as the experimental units for RNA-sequencing and differential-expression analysis.

### 2.4 RNA extraction

For RNA extraction, samples were thawed on ice, and excess RNAlater was removed carefully by pipetting. The cartilage was then lysed in buffer RLT (from RNeasy Micro Kit) containing 1% β-mercaptoethanol and homogenised on ice using a TissueRuptor II homogenizer (9002755, Fisher Scientific, Loughborough, UK) with disposable probes (990890). Homogenisation was carried out twice for 15 s, with a 5 s cooling interval between cycles. The lysates were subsequently incubated with proteinase K (19131) at 55°C for 15 min. After centrifugation, the supernatant was transferred to a fresh tube and combined with 0.5 volumes of 100% ethanol. Total RNA was purified using the RNeasy Micro Kit following the manufacturer’s protocol.

### 2.5 RNA sequencing (RNAseq)

RNA quantity and integrity were assessed using an Agilent 5400 Fragment Analyzer. All RNA samples had absorbance ratio of 260/280 > 1.90, and an RNA integrity number (RIN) greater than 7.0. Poly(A)-selected sequencing libraries were prepared by Novogene and sequenced using 150 bp paired-end reads on an Illumina NovaSeq X Plus platform. Raw data was available on GEO with ID GSE343839.

### 2.6 RNAseq analysis

RNAseq data was analysed using the txseq pipelines (https://github.com/sansomlab/txseq). Sequence reads were aligned to the mouse genome using HISAT2[34] (version 2.1.0) with a “genome_trans” index built from the genome Mus musculus GRCm39, version 110 annotations. Sequencing quality was assessed using pipeline_fastqc.py. The mean alignment rate across samples was 92.0%. Mapped reads were quantified using featureCounts with Ensembl release 110 annotations and default parameters [35]. Transcript-per-million (TPM) values were estimated using Salmon v0.9.1 [36] with a quasi-mapping index generated from Ensembl release 110 transcript annotations using *k* = 31, and GC bias correction was enabled using the --gcBias option.

Differential expression analysis was performed using the Bioconductor package DESeq2 v1.34.0 [37]. Before analysis, genes were filtered to retain protein-coding genes (17,295) with a total count greater than zero across all samples. Gene set enrichment analysis was performed using fgsea [38] with the multilevel procedure. Genes were ranked according to the DESeq2 differential expression results, and enrichment was tested against Hallmark pathway annotations [39].

### 2.7 Reanalysis of the endothelial-cell RNA-seq dataset

An independent shear-activated endothelial-cell RNA-seq dataset (GSE103672) [40] was reanalysed. The dataset examined human umbilical vein endothelial cells (HUVECs) exposed to pulsatile shear stress (Laminar flow shear) of 12 ± 5 dyn/cm² at multiple time points (this shear stress is estimated to be comparable with, if somewhat lower, than on the mice joints articular cartilage during walking, see Supplementary information). In the present study, data collected after 6 h of shear exposure were analysed. Differential gene-expression and Hallmark pathway-enrichment analyses were performed using DESeq2 and fgsea, respectively. Human gene symbols were converted to their corresponding mouse orthologs for comparison with our datasets. The full names of the genes mentioned in the results are provided in Table 1.

**Table 1.** Gene symbol and full gene name of the genes listed in the results.

| **Gene symbol** | **Full gene name** |
|---|---|
| *Ace* | Angiotensin I converting enzyme |
| *Adam12* | ADAM metallopeptidase domain 12 |
| *Adamts2* | ADAM metallopeptidase with thrombospondin type 1 motif 2 |
| *Adamts4* | ADAM metallopeptidase with thrombospondin type 1 motif 4 |
| *Adamts5* | ADAM metallopeptidase with thrombospondin type 1 motif 5 |
| *Akap12* | A-kinase anchoring protein 12 |
| *Bdkrb2* | Bradykinin receptor B2 |
| *C1qtnf6* | C1q and tumor necrosis factor related protein 6 |
| *Ccl2* | C-C motif chemokine ligand 2 |
| *Col10a1* | Collagen type X alpha 1 chain |
| *Col15a1* | Collagen type XV alpha 1 chain |
| *Col4a1* | Collagen type IV alpha 1 chain |
| *Cryab* | Crystallin alpha B |
| *Ddx11* | DEAD/H-box helicase 11 |
| *Emp1* | Epithelial membrane protein 1 |
| *F2rl2* | Coagulation factor II thrombin receptor like 2 |
| *Fam89a* | Family with sequence similarity 89, member A |
| *Fscn1* | Fascin actin-bundling protein 1 |
| *Fstl3* | Follistatin-like 3 |
| *Gnaz* | G protein subunit alpha Z |
| *Gp5* | Glycoprotein V platelet |
| *Gpx7* | Glutathione peroxidase 7 |
| *Hnrnpm* | Heterogeneous nuclear ribonucleoprotein M |
| *Il1b* | Interleukin 1 beta |
| *Il4ra* | Interleukin 4 receptor alpha |
| *Il6* | Interleukin 6 |
| *Inhba* | Inhibin subunit beta A |
| *Insig1* | Insulin-induced gene 1 |
| *Itga2b* | Integrin alpha 2b |
| *Kdr* | Kinase insert domain receptor |
| *Klf2* | Kruppel-like factor 2 |
| *Mmp3* | Matrix metallopeptidase 3 |
| *Mpz* | Myelin protein zero |
| *Nid2* | Nidogen 2 |
| *Ogn* | Osteoglycin |
| *Pdlim4* | PDZ and LIM domain 4 |
| *Plaur* | Plasminogen activator, urokinase receptor |
| *Ppic* | Peptidylprolyl isomerase C |
| *Prim1* | DNA primase subunit 1 |
| *Qsox1* | Quiescin sulfhydryl oxidase 1 |
| *Qsox1* | Quiescin Q6 sulfhydryl oxidase 1 |
| *Sema7a* | Semaphorin 7A |
| *Serpine1* | Serpin family E member 1 |
| *Slfn5* | Schlafen family member 5 |
| *Sox17* | SRY-box transcription factor 17 |
| *Tgfbi* | Transforming growth factor beta induced |
| *Timp1* | TIMP metallopeptidase inhibitor 1 |
| *Treml1* | Triggering receptor expressed on myeloid cells-like 1 |
| *Ttyh1* | Tweety family member 1 |
| *Wwtr1* | WW domain-containing transcription regulator 1 |

### 2.8 Statistical analysis

Differential expression between experimental groups was assessed using the Wald test implemented in DESeq2. Resulting *p* values were adjusted for multiple testing using the Benjamini–Hochberg (BH) method to control the false discovery rate (FDR). Genes with an adjusted P value < 0.05 were considered significantly differentially expressed unless otherwise specified. Statistical significance of pathway enrichment was determined based on permutation testing implemented in fgsea package, and *p* values were corrected using the BH procedure. Pathways with an adjusted *P* value < 0.05 were considered significantly enriched.

## 3. Results

### 3.1. Transcriptomic profiling of cartilage samples reveals distinct differences between groups

Principal component analysis (PCA) demonstrated distinct clustering of the sham, DMM-PBS, and DMM-pMH groups (Fig. 2A). The first two principal components accounted for 65.857% and 11.831% of the total variance, respectively. DMM-PBS samples were separated from sham samples predominantly along PC2, whereas DMM-pMH samples showed a separation along PC1, indicating that both DMM surgery and pMH treatment contributed substantially to the overall transcriptional variation.

**Figure 2.**
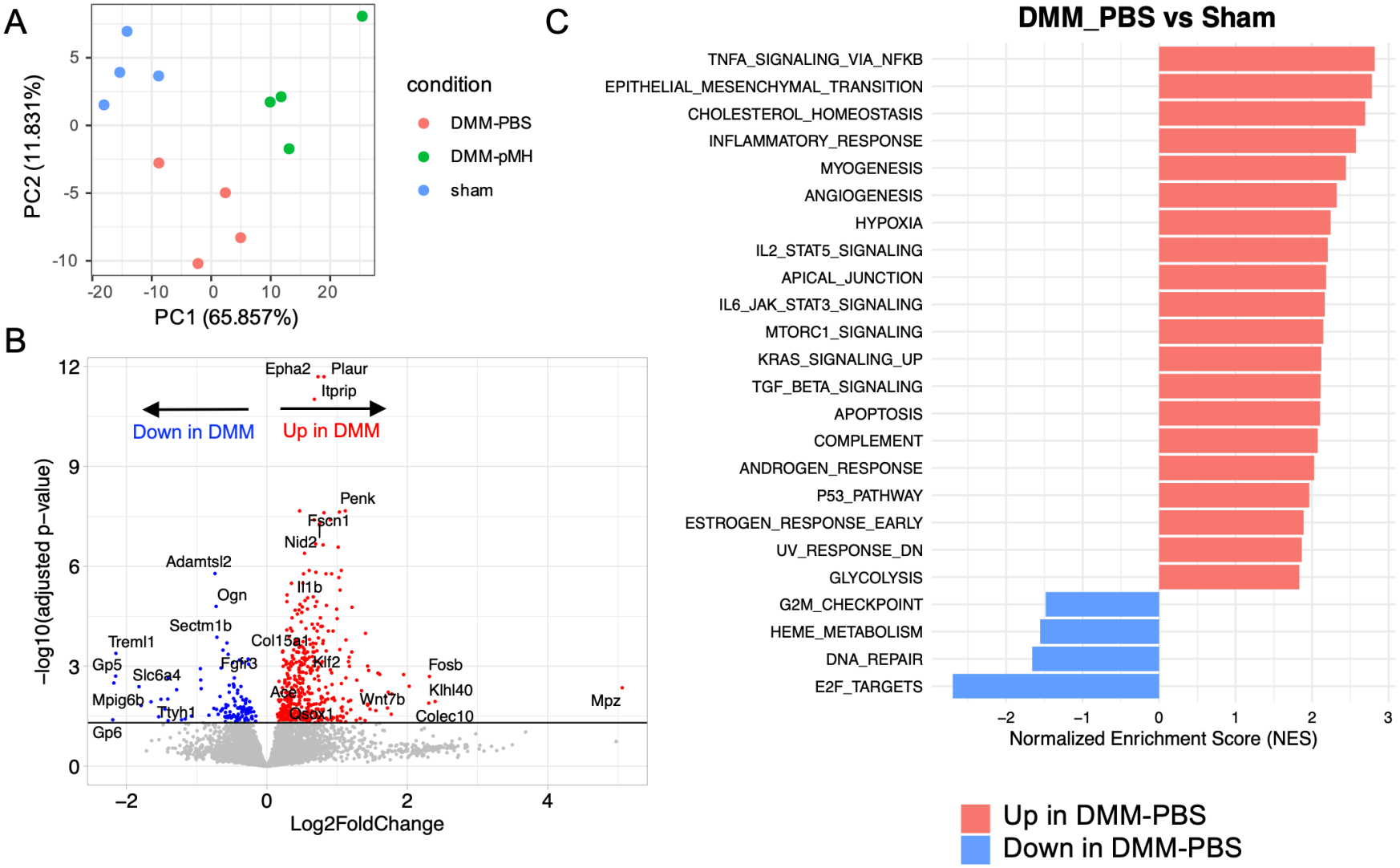
Differential gene expression induced by DMM surgery in murine articular cartilage. (A) PCA plot of RNAseq data, illustrating the overall transcriptional differences among the experimental groups based on genes with significant variation in expression. (B) Volcano plot showing differentially expressed genes in the DMM-PBS compared with the sham. Red and blue dots indicate significantly upregulated and downregulated genes in DMM-PBS group, respectively, defined by an adjusted p value (padj) < 0.05. (C) The top significantly enriched Hallmark pathways identified by gene set enrichment analysis of the DMM-PBS versus the sham (padj < 0.05). n = 4 independent biological replicates per condition; each replicate comprised cartilage pooled from 4 mice.

### 3.2. DMM surgery induces an acute inflammatory and tissue-remodelling transcriptional response in articular cartilage

Differential expression analysis revealed a broad acute transcriptional response in the DMM-PBS group compared with the sham. 591 genes were significantly regulated (DESeq2, Benjamini-Hochberg (BH, adj p<0.05) (Figure 2B, Supplementary Table S1). Of note, 460 genes were upregulated, and 131 genes were downregulated in the DMM-PBS group. Representative upregulated genes included *Plaur*, *Il1b*, and *Fscn1*, whereas *Adamts2* and *Ogn* were among the significantly downregulated genes. Gene set enrichment analysis using FGSEA with BH correction identified coordinated changes in Hallmark pathway in DMM-PBS cartilage (padj < 0.05, Supplementary Table S2). The top 20 positively enriched pathways and all negatively enriched pathways are shown in Figure 2C. Positively enriched gene sets were broadly associated with inflammation, cellular stress response and tissue remodelling. Inflammation-related pathways included TNFα signalling via NF-κB, Inflammatory response, IL-6/JAK/STAT3 signalling, IL-2/STAT5 signalling, and KRAS signalling. Cellular stress response include Hypoxia, Cholesterol Homeostasis, Apoptosis and “UV Response down”. Enrichment of Epithelial–mesenchymal transition (EMT), TGF-β signalling, Myogenesis, Angiogenesis, and Apical junction pathways further indicated early changes in tissue-remodelling and cell–matrix regulatory functions. Four pathways were negatively enriched, including E2F targets, DNA repair, HEME metabolism, and the G2/M checkpoint. Because three of these pathways are closely associated with cell-cycle regulation, these findings suggest that DMM-induced joint destabilization suppresses cell-cycle-related transcriptional programs in articular cartilage. Collectively, DMM surgery rapidly altered the cartilage transcriptome, activating inflammatory, stress-response, metabolic, and tissue-remodelling pathways while suppressing cell-cycle-associated processes.

### 3.3. Transcriptional effects of pMH treatment in DMM cartilage

Having defined the transcriptional response to DMM relative to sham cartilage, we next examined how intra-articular pMH administration altered gene expression in the context of DMM. Comparison of DMM-pMH with DMM-PBS cartilage identified 516 differentially expressed genes (DESeq2, BH-adjusted P < 0.05), of which 284 were upregulated and 232 were downregulated in response to pMH treatment (Fig. 3A and Supplementary Table S3).

**Figure 3.**
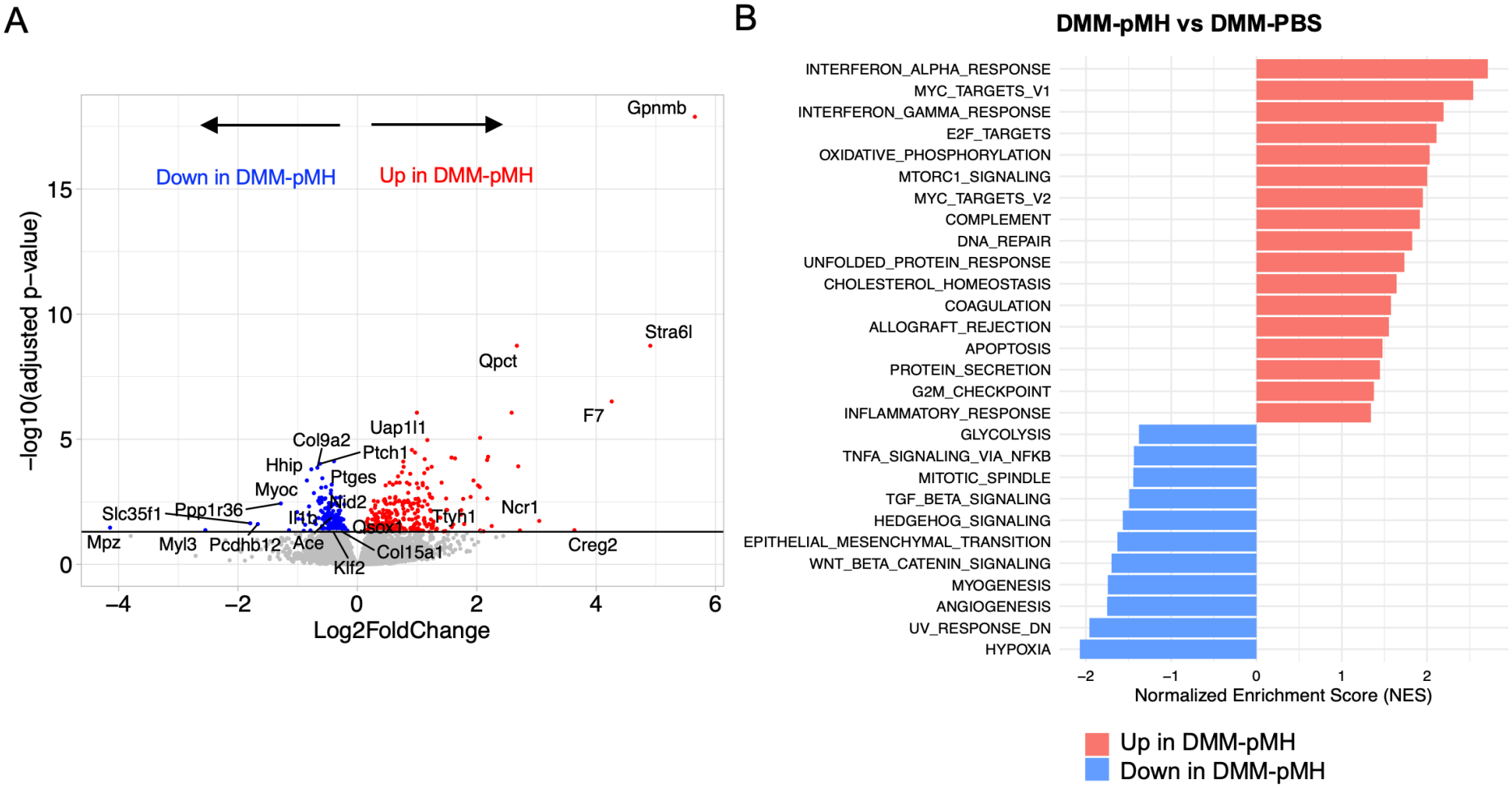
Differential gene expression in pMH-treated cartilage following DMM surgery. (A) Volcano plot showing differentially expressed genes in the DMM-pMH group compared with DMM-PBS group. Red and blue dots indicate significantly upregulated and downregulated genes in DMM-pMH group, respectively, defined by an adjusted p value (padj) < 0.05. (B) The significantly enriched Hallmark pathways identified by gene set enrichment analysis of the DMM-pMH group versus the DMM-PBS group (padj < 0.05). n = 4 independent biological replicates per condition; each replicate comprised cartilage pooled from four mice.

FGSEA revealed that pMH treatment was associated with coordinated changes across multiple Hallmark pathways (BH-adjusted P < 0.05; Fig. 3B and Supplementary Table S4). Negative enrichment was observed in pathways associated with inflammatory signalling, extracellular matrix and tissue remodelling, and cellular metabolism, including TNFα signalling via NF-κB, TGF-β signalling, EMT, WNT/β-catenin signalling, angiogenesis, hypoxia, and glycolysis. In contrast, positive enrichment was observed in interferon responses together with pathways related to cell-cycle regulation, oxidative phosphorylation, mTORC1 signalling, DNA repair, and protein homeostasis. These findings clearly show that pMH administration induces a broad transcriptional response in DMM cartilage, including suppression of several inflammatory and tissue-remodelling programmes.

### 3.4. pMH lubricant reverses selective DMM-induced transcriptional gene and pathway regulation in articular cartilage

We next directly compared the DMM-associated responses (DMM-PBS vs Sham) and pMH-associated transcriptional responses (DMM-pMH vs DMM-PBS) to determine whether pMH preferentially suppresses, promotes, or acts independently of the molecular changes induced by DMM. Forty-four genes were significantly differentially expressed in both comparisons (Fig. 4A). To assess the broader relationship between the two responses, we examined all 591 genes that were significantly altered in DMM-PBS cartilage relative to sham controls and analyzed the correlation of their log2 fold changes with those observed in the DMM-pMH versus DMM-PBS comparison (Fig. 4B). This analysis revealed a modest but highly significant inverse correlation between the two datasets (Pearson’s *r* = −0.353, *P* = 8.15 × 10^−19^), indicating that pMH treatment generally shifted the expression of DMM-responsive genes in the opposite direction to that induced by DMM.

**Figure 4.**
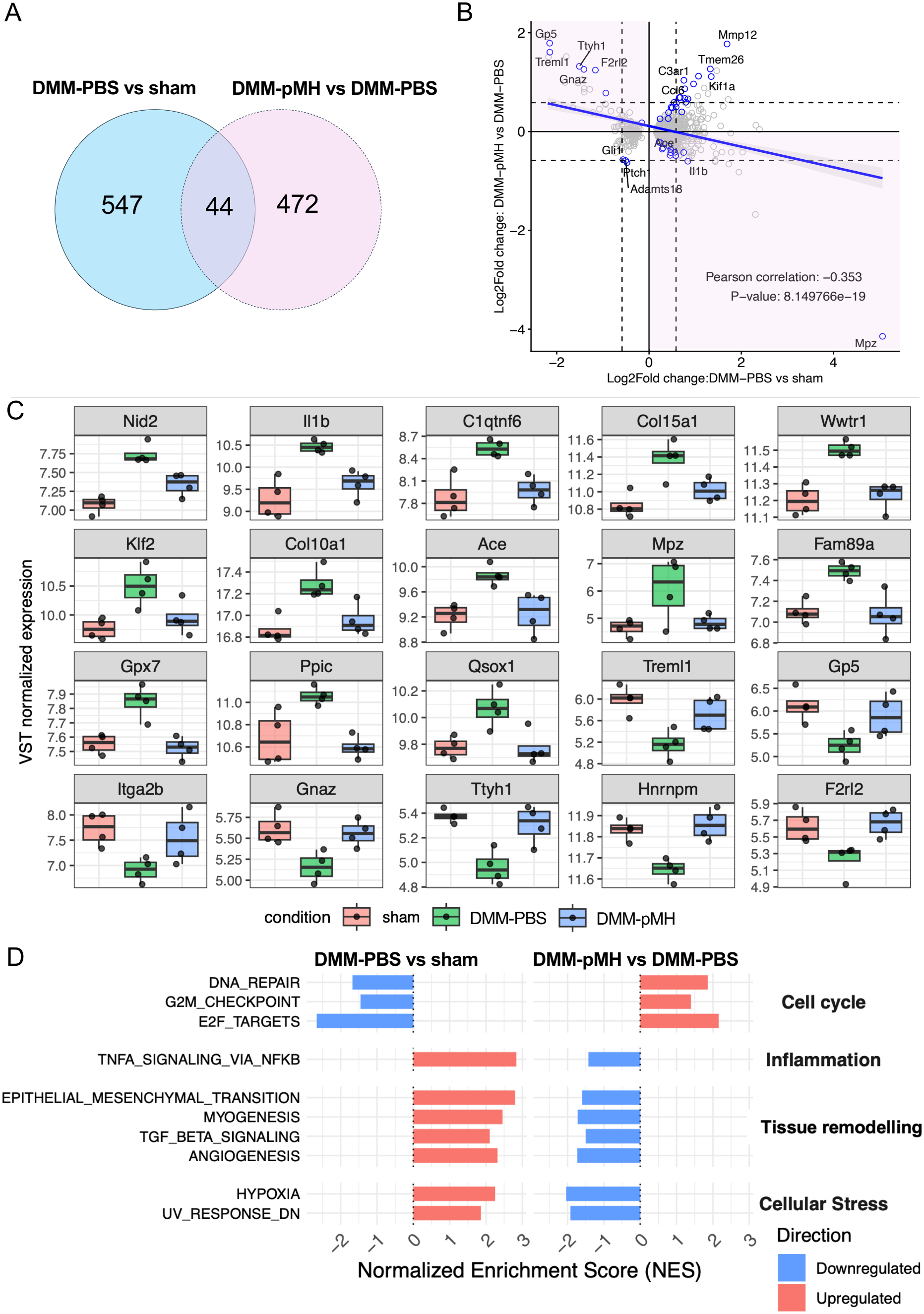
pMH lubricant reverses selective DMM-induced transcriptional changes in articular cartilage. (A) Venn diagram showing the overlap between significantly differentially expressed genes identified in the DMM-PBS versus sham and DMM-pMH versus DMM-PBS. (B) Correlation of gene-level expression changes between the two comparisons, plotted as the log2 fold change in DMM-pMH versus DMM-PBS against the log2 fold change in DMM-PBS versus sham. Genes that were significantly differentially expressed in both comparisons are highlighted in blue. (C) Expression of the 20 genes that were significantly differentially expressed in both the DMM-PBS versus sham and DMM-pMH versus DMM-PBS comparisons. Each point represents one independent biological replicate comprising cartilage pooled from four mice. Boxplots show the median and interquartile range; n = 4 independent biological replicates per condition. (D) Bar plot showing the inversed significantly enriched pathways between the DMM-PBS versus sham and DMM-PMH versus DMM-PBS, grouped according to their involvement in cell-cycle, inflammation, tissue remodelling or cellular stress response.

Box plots of the top 20 genes significantly altered by DMM and subsequently regulated in the opposite direction by pMH treatment are shown in Fig. 4C. For several genes, including *Klf2, Col10a1, Wwtr1, Gpx7, Qsox1, Gnaz,* and *Ttyh1*, expression in DMM-pMH cartilage was returned to levels observed in sham controls. Other genes, including *Il1b, Nid2, Col15a1, Treml1,* and *Gp5*, showed partial rather than complete return to sham surgery levels. These patterns indicated that pMH suppressed a defined subset of DMM-regulated genes, although the magnitude of restoration to sham control levels varied between genes.

A similar opposing pattern was observed at the pathway level (Fig. 4D). Cell-cycle-related pathways, including E2F targets, the G2/M checkpoint, and DNA repair, were suppressed by DMM but enriched following pMH treatment. In contrast, DMM-associated enrichment of inflammation, tissue-remodelling, and cellular stress pathways—including TNFα signalling via NF-κB, EMT, TGF-β signalling, Angiogenesis, Hypoxia, and UV-response-down—was attenuated or reversed by pMH treatment. Several other DMM-associated pathways, including cytokine/JAK–STAT signalling, Cell-junction and Notch signalling, stress-response pathways, growth-factor signalling, hormone-responsive programmes and lipid metabolism, showed no significant change following pMH treatment, indicating that the response was selective rather than a global reversal of the DMM transcriptome.

Overall, pMH broadly reversed DMM-induced pathway-level changes, restoring cell-cycle programmes while suppressing inflammatory, remodelling, and stress responses. pMH also altered several pathways that were not significantly enriched following DMM alone, including Positive enrichment of interferon-α response, MYC targets, and Protein secretion, and negative enrichment of the KRAS signalling down signature, Mitotic spindle, Hedgehog signalling, and WNT/β-catenin signalling.

### 3.5. pMH sensitive DMM-associated pathways overlap with endothelial shear-response pathways

Although endothelial shear stress and mechanical shear stress in the destabilised joint occur in distinct cellular, tissue, and mechanical environments, both are thought to involve responses to shear-associated mechanical cues. We next investigate how the DMM-associated transcriptional and pathway changes compared with shear-responsive pathways identified in endothelial cells.

We reanalysed an existing published endothelial cell RNA-seq dataset (GSE103672)[40] in which endothelial cells exposed to laminar shear stimulation for 6 h were compared with cells maintained under static conditions (Fig. 5A). Comparison of the differentially expressed genes in the laminar shear versus static and DMM-PBS versus sham datasets identified 174 genes that were significantly regulated in both comparisons (BH-adjusted P < 0.05; Fig. 5B). These shared genes were classified into four clusters according to the direction of expression change: C1, upregulated in both comparisons; C2, upregulated by laminar shear but downregulated following DMM; C3, downregulated in both comparisons; and C4, downregulated by laminar shear but upregulated following DMM. The complete list of these genes and their cluster assignments is provided in Supplementary Table S5.

**Figure 5.**
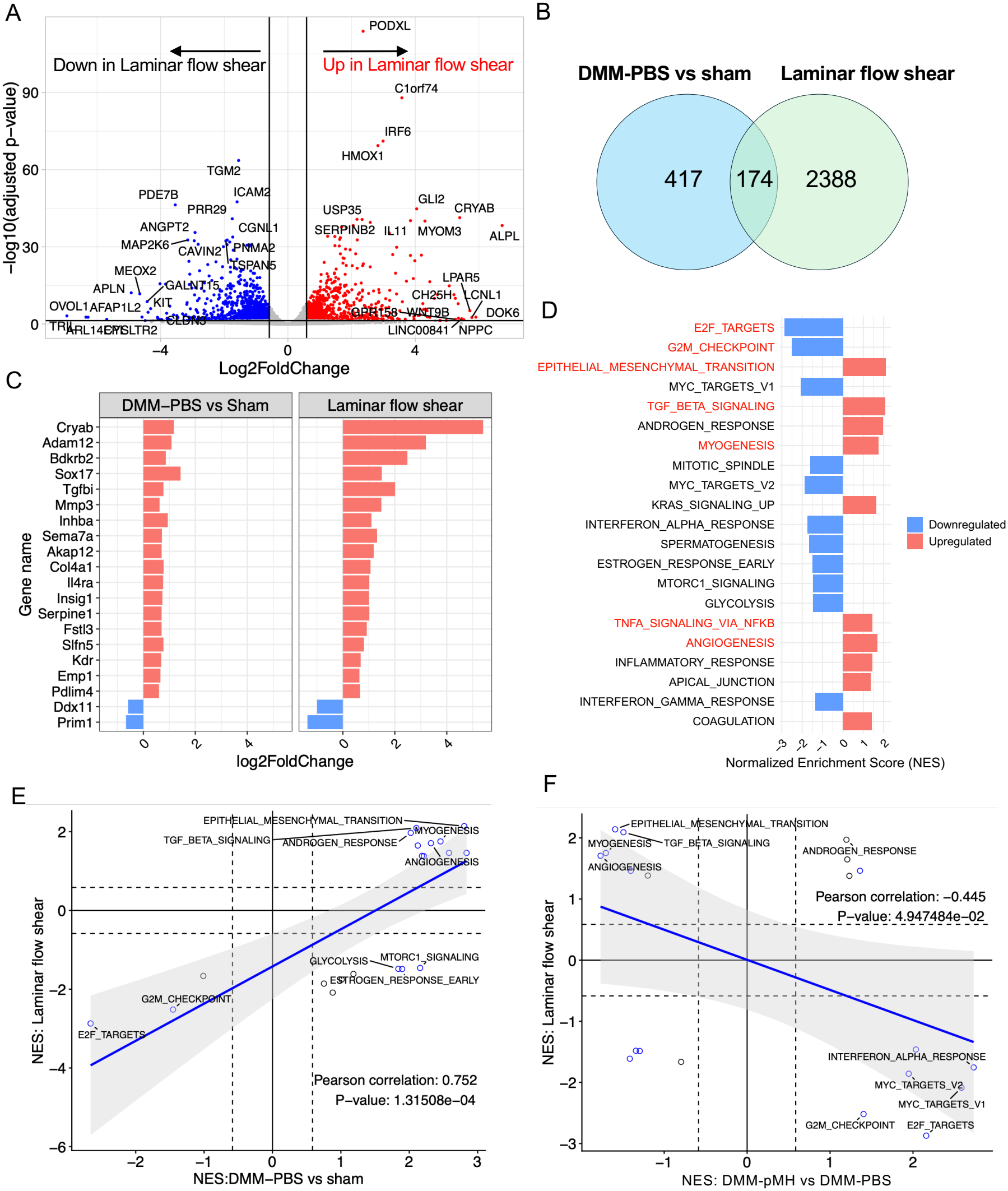
pMH suppresses DMM-induced pathways shared with an independent endothelial shear-response dataset. (A) Volcano plot showing differentially expressed genes in endothelial cells exposed to laminar shear stress compared with static controls. (B) Venn diagram showing the overlap between significantly differentially expressed genes identified in the laminar shear stress versus static and DMM-PBS versus sham comparisons. (C) Boxplot of genes in cluster C1 and C3 with absolute fold change > 1.5. (D) The significantly enriched Hallmark pathways identified by FGSEA in endothelial with laminar shear stress stimulation compared with static controls (padj < 0.05). Pathways that were reversed by pMH in the DMM-pMH vs DMM-PBS comparation are highlighted in red. (E) Positive correlation between pathway enrichment in laminar shear stress versus static conditions and DMM-PBS versus sham. (F) Negative correlation between pathway enrichment in laminar shear stress versus static conditions and DMM-pMH versus DMM-PBS. Pearson correlation coefficients and corresponding P values are shown in panels E and F. All pathways significantly regulated by laminar shear stress versus static conditions are plotted; pathways that were also significantly regulated in the DMM-PBS versus sham or DMM-pMH versus DMM-PBS comparisons are highlighted in blue.

Among the 174 shared genes, 99 were regulated in the same direction in both comparisons, whereas 75 showed opposing patterns. Genes with the largest changes in expression (absolute fold change > 1.5) in cluster C1 and C3 are presented in Fig. 5C. The function of those genes associated with tissue/ECM remodelling (*Adam12*, *Akap12, Col4a1, Fstl3, Inhba, Kdr, Mmp3, Sema7a, Serpine1, Sox17,* and *Tgfbi*), inflammatory signalling (*Bdkrb2, Il4ra, Sema7a,* and *Slfn5*), cellular stress and metabolism (*Cryab, Emp1, Insig1, and Pdlim4*), and cell-cycle/DNA replication (*Ddx11* and *Prim1*). Overall, these results suggest that DMM and laminar shear induce partially overlapping transcriptional responses, although a subset of genes was regulated in opposite directions.

The enrichment of Hallmark pathways regulated by laminar flow shear in endothelial is presented in Fig. 5D We next compared pathway level responses in the endothelial shear dataset with those observed following DMM surgery or pMH treatment (Fig. 5E, F, Supplementary Table S6). Among Hallmark pathways significantly enriched in the laminar shear stress versus static comparison, enrichment scores were strongly and positively correlated with those from the DMM-PBS versus sham comparison (Pearson’s r = 0.752, P = 1.31 × 10^−4^; Fig. 5E). In contrast, enrichment scores were negatively correlated between the laminar shear stress versus static and DMM-pMH versus DMM-PBS comparisons (Pearson’s r = −0.445, P = 4.94 × 10^−2^; Fig. 5F), suggesting that pMH treatment opposed a subset of common shear-associated pathway responses. Pathways that were significantly enriched in both comparisons are highlighted in blue.

Importantly, of the eight shear-responsive pathways that were regulated in the same direction in the laminar shear versus static (Fig 5D) and DMM-PBS versus sham (Fig. 4D), seven of them were regulated in the opposite direction following pMH treatment. These included EMT, TGF-β signalling, Angiogenesis, Myogenesis, TNFα signalling via NF-κB, G2/M checkpoint, and E2F targets. Collectively, these findings suggest that pMH counteracts a subset of DMM-associated transcriptional functions that are also shared with shear-responsive pathways in another tissue. This analysis thus identifies common mechanosensitive pathway signatures associated with shear stress across distinct tissue contexts.

## 4. Discussion

The present study provides a transcriptome-wide analysis of the acute response of articular cartilage to joint destabilization and shows the contribution of pMH to altering this response. 6 h after DMM surgery, cartilage displayed broad activation of inflammatory, stress-response and extracellular matrix-remodelling responses, together with suppression of cell-cycle-associated pathways (i.e. those reflecting acute stress-induced withdrawal from biosynthetic or proliferative activity). pMH treatment reversed much of this transcriptional pattern across many DMM-responsive genes and pathways. Comparison with an independent endothelial shear-response dataset provides further evidence that the responses induced by DMM and reversed by injection with pMH overlap with those induced by laminar flow shear stress applied to endothelial cells. In other words, our results show that there is a conserved response to tissue shear stress, and demonstrate a suppressive effect of intra-articular pMH in reducing cartilage shear stress after DMM.

Sham surgery controls for anaesthesia, arthrotomy (cutting the skin and joint capsule) and tissue handling. This allows one to better define the complex biological response induced by mechanical destabilization and the earliest molecular response of post-traumatic OA, which triggers inflammatory, metabolic, and matrix-remodelling signals, before cartilage loss and secondary degenerative changes develop.

Articular cartilage transcriptomic analysis have been performed following experimental mechanical loading of cartilage explants from larger species e.g. bovine [41], equine [42]. However, in vitro loading models are limited because the applied mechanical loads may not fully reproduce the complex in vivo loading environment, and experiments are commonly performed on cartilage explants under unconfined compression, following removal from their native tissue attachments [43–45]. Microdisssection of the articular cartilage following destabilisation of the joint allows one to examine mechanosensitive changes as a consequence of the complex resulting mechanical environment with physiological relevance to those changes occurring early in OA. The changes in cartilage contact mechanics lead to a combination of altered shear, compression, strain and fluid movement in the tissue. This most likely leads to both shear-responsive and compression-responsive genes being regulated as our group have previously suggested [21]. The current transcriptomic analysis extends earlier studies by showing that a proportion of the early joint destabilisation response is pMH-sensitive; since the main effect of pMH is to lubricate the cartilage, this suggests that these responses are particularly shear stress-dependent.

Several mechanisms of cartilage mechanosignalling have been described. Chondrocytes may sense mechanical stimulation directly through integrins [46, 47], the cytoskeleton [10], primary cilia [48] and mechanically gated ion channels [49], and indirectly through the mechanically induced release of matrix-sequestered growth factors[11]. These upstream sensors then activate several pathways detected in the present study, including NF-κB [50], TGF-β [51], hypoxia [52], apoptosis [53], and tissue remodelling [54].

The enrichment of TNFα signalling via NF-κB, inflammatory response, and IL-6–JAK–STAT3 signalling following DMM (as seen in Figure 2) is consistent with mechanoflammation upon cartilage injury [17]. The reversing regulation of these inflammatory pathways following pMH treatment suggests that improved lubrication may be able to attenuate DMM-associated mechanoflammation and improve (i.e. slow down) subsequent development of OA. EMT, TGF-β signalling, myogenesis, angiogenesis and apical-junction enrichment indicate concurrent reorganization of cell–matrix interactions and cartilage phenotype. Enrichment of hypoxia, apoptosis and stress-response pathways further indicates that destabilization rapidly altered the cellular environment and generated a rapid cellular-stress response. Conversely, the suppression of E2F targets, the G2/M checkpoint and DNA-repair pathways may reflect acute stress-induced withdrawal from biosynthetic or proliferative activity [55].

The inverse correlation across all 591 genes regulated between pMH-DMM and PBS-DMM confirms the strength of the suppressive effects of pMH after joint destabilisation and is also represented by a 20-gene set high-confidence core of this response. Several of the 20 genes have known links to mechanical or flow-dependent regulation. *Wwtr1 (*WW domain-containing transcription regulator protein 1) gene encoding the mechanotransduction effector TAZ, connects matrix stiffness and cytoskeletal tension with transcriptional regulation [56]. *Klf2* (Krüppel-like factor 2) is a well-established shear-responsive transcription factor, particularly in endothelial cells [57], while *Ace* (Angiotensin I converting enzyme) has also been linked to shear sensing [58]. *Ttyh1* (Tweety Family Member 1) is associated with osmotic and mechanical responses [59].

The selective pattern of pMH-suppressed genes after joint destabilisation is consistent with the action of a boundary lubricant, which would be expected to influence responses that depend strongly on surface articulation and shear while having less effect on pathways driven primarily by compression, tissue injury or other consequences of joint destabilization.

Several pathways were significantly altered by pMH despite showing no significant change after DMM alone. These pMH-specific effects may extend beyond simple friction reduction. Formation of a hydrated boundary layer could alter contact stress, matrix deformation, fluid pressurization and transport across the cartilage surface. The pMH coating on the cartilage may also modify protein adsorption or interact with synovial and other joint cells. These combined mechanical and material-associated effects may contribute to the observed changes in cholesterol homeostasis, interferon responses and protein secretion.

Importantly, many of the transcriptional programmes modified by pMH are implicated in OA pathogenesis. Their rapid regulation following DMM, before structural cartilage damage develops, is therefore consistent with an early disease-initiating molecular response. The ability of pMH to attenuate or reverse several of these OA-relevant programmes suggests that restoration of boundary lubrication may interrupt this mechanical pathogenic cascade at an upstream stage, by reducing friction-associated mechanical signals. This approach may be therapeutically important. Although the present study examines the acute transcriptional events and does not establish long-term disease modification, the coordinated reversal of OA-associated pathways provides a mechanistic rationale for the use of lubricants in OA and for further evaluation of pMH lubrication in longer term studies.

## 5. Conclusions

This transcriptome study demonstrates that acute joint destabilisation induces a broad mechanoinflammatory and tissue-remodelling response in articular cartilage, which can be modulated by pre-injection with pMH lubricant. The identified lubrication-sensitive pathways overlapped with those induced by endothelial cells after shear stress. These findings support the presence of a shear-responsive signals within the early response to joint destabilization. Overall, the above results clearly extend the role of boundary lubrication, as provided by pMH, beyond passive reduction of wear to the control of mechano-biological signals transmitted across the articular surface. This study supports the testing and validation of tribological interventions in osteoarthritis risk associated with joint destabilisation.

## 6. Acknowledgements

We thank the Arthritis UK Centre for OA Pathogenesis Grants 20205 and 21621, European Research Council (Advanced Grant Cartilube grant 743016), the Petroleum Research Fund of the American Chemical Society (Grant 55089-ND10), the Israel Science Foundation (grant 901/24), for support of this work. E.M. would like to thank the Azrieli Foundation for the International Postdoctoral Fellowship (2022–2025).

## References

[1] S. Jahn, J. Seror, J. Klein, Lubrication of articular cartilage, Annu. Rev. Biomed. Eng. 18(1) (2016) 235–258.

[2] H. Forster, J. Fisher, The influence of loading time and lubricant on the friction of articular cartilage, Proc. Inst. Mech. Eng. H: J. Eng. Med. 210(2) (1996) 109–119.

[3] W. Lin, J. Klein, Recent progress in cartilage lubrication, Adv. Mater. 33(18) (2021) 2005513.

[4] J. Seror, L. Zhu, R. Goldberg, A.J. Day, J. Klein, Supramolecular synergy in the boundary lubrication of synovial joints, Nat. Commun. 6(1) (2015) 6497.

[5] R. Krishnan, M. Kopacz, G.A. Ateshian, Experimental verification of the role of interstitial fluid pressurization in cartilage lubrication, J. Orthop. Res. 22(3) (2004) 565–570.

[6] B. Hills, Boundary lubrication in vivo, Proc. Inst. Mech. Eng. H: J. Eng. Med. 214(1) (2000) 83–94.

[7] B.A. Hills, Oligolamellar lubrication of joints by surface active phospholipid, J. Rheumatol. 16(1) (1989) 82–91.

[8] R.L. Smith, D.R. Carter, D.J. Schurman, Pressure and shear differentially alter human articular chondrocyte metabolism: a review, Clin. Orthop. Relat. Res. 427 (2004) S89–S95.

[9] R. Lane Smith, M. Trindade, T. Ikenoue, M. Mohtai, P. Das, D. Carter, S. Goodman, D. Schurman, Effects of shear stress on articular chondrocyte metabolism, Biorheology 37(1-2) (2000) 95–107.

[10] T. Hodgkinson, D.C. Kelly, C.M. Curtin, F.J. O’Brien, Mechanosignalling in cartilage: an emerging target for the treatment of osteoarthritis, Nat. Rev. Rheumatol. 18(2) (2022) 67–84.

[11] T.L. Vincent, O. McClurg, L. Troeberg, The extracellular matrix of articular cartilage controls the bioavailability of pericellular matrix-bound growth factors to drive tissue homeostasis and repair, Int. J. Mol. Sci. 23(11) (2022) 6003.

[12] J. Martel-Pelletier, Pathophysiology of osteoarthritis, Osteoarthritis Cartilage 12 (2004) 31–33.

[13] D.J. Hunter, D. Schofield, E. Callander, The individual and socioeconomic impact of osteoarthritis, Nat. Rev. Rheumatol. 10(7) (2014) 437–441.

[14] F. Guilak, Biomechanical factors in osteoarthritis, Best Pract. Res. Clin. Rheumatol. 25(6) (2011) 815–823.

[15] D.T. Felson, Risk factors for osteoarthritis: understanding joint vulnerability, Clin. Orthop. Relat. Res. 427 (2004) S16–S21.

[16] L. Zhu, P. Kamalathevan, L.A. Koneva, J.M. Zarebska, A. Chanalaris, H. Ismail, A. Wiberg, M. Ng, H. Muhammad, J. Walsby-Tickle, Variants in ALDH1A2 reveal an anti-inflammatory role for retinoic acid and a new class of disease-modifying drugs in osteoarthritis, Sci. Transl. Med. 14(676) (2022) eabm4054.

[17] T.L. Vincent, Mechanoflammation in osteoarthritis pathogenesis, Semin. Arthritis. Rheum. 49(3, Supplement) (2019) S36–S38.

[18] L. Zhu, W. Lin, M. Kluzek, J. Miotla-Zarebska, V. Batchelor, M. Gardiner, C. Chan, P. Culmer, A. Chanalaris, R. Goldberg, J. Klein, T.L. Vincent, Liposomic lubricants suppress acute inflammatory gene regulation in the joint in vivo, Acta Biomater. 198 (2025) 366–376.

[19] R.F. Loeser, Molecular mechanisms of cartilage destruction: mechanics, inflammatory mediators, and aging collide, Arthritis. Rheum. 54(5) (2006) 1357.

[20] K.L. Culley, P. Singh, S. Lessard, M. Wang, B. Rourke, M.B. Goldring, M. Otero, Mouse models of osteoarthritis: surgical model of post-traumatic osteoarthritis induced by destabilization of the medial meniscus, Osteoporosis and Osteoarthritis, Springer, 2020, pp. 223–260.

[21] A. Burleigh, A. Chanalaris, M.D. Gardiner, C. Driscoll, O. Boruc, J. Saklatvala, T.L. Vincent, Joint immobilization prevents murine osteoarthritis and reveals the highly mechanosensitive nature of protease expression in vivo, Arthritis. Rheum. 64(7) (2012) 2278–2288.

[22] R.F. Loeser, A.L. Olex, M.A. McNulty, C.S. Carlson, M. Callahan, C. Ferguson, J.S. Fetrow, Disease progression and phasic changes in gene expression in a mouse model of osteoarthritis, PLoS One 8(1) (2013) e54633.

[23] M. Gardiner, T. Vincent, C. Driscoll, A. Burleigh, G. Bou-Gharios, J. Saklatvala, H. Nagase, A. Chanalaris, Transcriptional analysis of micro-dissected articular cartilage in post-traumatic murine osteoarthritis, Osteoarthritis Cartilage 23(4) (2015) 616–628.

[24] J. Liu, M. Zhan, H. Huang, J. Wang, C. Ni, X. Zhou, H. Küttner, C. Song, X. Shi, A. Pich, Multi-Responsive Dendrimer-Hyaluronic Acid Hydrogel With Lubricating and Immunoregulatory Functions for Synergistic Osteoarthritis Therapy, Adv. Funct. Mater. (2026) e75118.

[25] T.J. Schnitzer, X. Chevalier, H. Rovsing, E. Lau, S.L. Boll, B. Brahmachari, R.C. Chou, T. Joshi, R. Wechsler, S.-L. Yao, Intra-articular MM-II for the treatment of knee osteoarthritis pain: Efficacy and safety results from a 26-week, phase 2b, placebo-controlled, double-blind, randomized dose-ranging trial, Osteoarthritis Cartilage 33(7) (2025) 897–906.

[26] E. Mitsou, J. Klein, Liposome-based interventions in knee osteoarthritis, Small 21(17) (2025) 2410060.

[27] G.D. Jay, B.C. Fleming, B.A. Watkins, K.A. McHugh, S.C. Anderson, L.X. Zhang, E. Teeple, K.A. Waller, K.A. Elsaid, Prevention of cartilage degeneration and restoration of chondroprotection by lubricin tribosupplementation in the rat following anterior cruciate ligament transection, Arthritis. Rheum. 62(8) (2010) 2382–2391.

[28] Y. Yang, H. Zhang, Intra-Articular Injection of Nanomaterials for the Treatment of Osteoarthritis: From Lubrication Function Restoration to Cell and Gene Therapy, Adv. Funct. Mater. 34(30) (2024) 2401547.

[29] X. Mao, Y. Yang, Y. Qian, K. Chen, Y. Zhao, S. Shang, Y. Cao, Y. Wang, Y. Li, H. Zhang, Hydration-Lubricated, Cartilage-Targeted, and Anti-Inflammatory Triple-Functional Nanospheres for the Treatment of Osteoarthritis, Adv. Funct. Mater. 35(48) (2025) e2501235.

[30] P. Yu, X. Peng, H. Sun, Q. Xin, H. Kang, P. Wang, Y. Zhao, X. Xu, G. Zhou, J. Xie, Inspired by lubricin: a tailored cartilage-armor with durable lubricity and autophagy-activated antioxidation for targeted therapy of osteoarthritis, Mater. Horiz. 11(21) (2024) 5352–5365.

[31] J. Wu, Y. Li, T. Shen, S. Zhang, Biomaterial-based joint lubricants for osteoarthritis: emerging multifunctional designs and therapeutic strategies, Biomed. Mater. (Bristol) 21(2) (2026) 022005.

[32] R. Wechsler, A. Bendele, R. Pinkus, G. Sarfati, R. Rotem, H. Kasem, K. Turjeman, Y. Barenholz, Empty large liposomes reduce cartilage degeneration in osteoarthritic rats by forming a lubricative coating, Osteoarthritis Cartilage 33(7) (2025) 848–860.

[33] W. Lin, N. Kampf, R. Goldberg, M.J. Driver, J. Klein, Poly-phosphocholinated liposomes form stable superlubrication vectors, Langmuir 35(18) (2019) 6048–6054.

[34] D. Kim, B. Langmead, S.L. Salzberg, HISAT: a fast spliced aligner with low memory requirements, Nat. Methods 12(4) (2015) 357–360.

[35] Y. Liao, G.K. Smyth, W. Shi, featureCounts: an efficient general purpose program for assigning sequence reads to genomic features, Bioinformatics 30(7) (2014) 923–930.

[36] R. Patro, G. Duggal, M.I. Love, R.A. Irizarry, C. Kingsford, Salmon provides fast and bias-aware quantification of transcript expression, Nat. Methods 14(4) (2017) 417–419.

[37] M.I. Love, W. Huber, S. Anders, Moderated estimation of fold change and dispersion for RNA-seq data with DESeq2, Genome Biol. 15(12) (2014) 550.

[38] G. Korotkevich, V. Sukhov, N. Budin, B. Shpak, M.N. Artyomov, A. Sergushichev, Fast gene set enrichment analysis, biorxiv (2016) 060012.

[39] A. Liberzon, C. Birger, H. Thorvaldsdóttir, M. Ghandi, J.P. Mesirov, P. Tamayo, The molecular signatures database hallmark gene set collection, Cell systems 1(6) (2015) 417–425.

[40] M.R. Maurya, S. Gupta, J.Y.-S. Li, N.E. Ajami, Z.B. Chen, J.Y.J. Shyy, S. Chien, S. Subramaniam, Longitudinal shear stress response in human endothelial cells to atheroprone and atheroprotective conditions, Proc. Natl. Acad. Sci. USA 118(4) (2021) e2023236118.

[41] P. Chan, A. Schlueter, P. Coussens, G. Rosa, R. Haut, M. Orth, Gene expression profile of mechanically impacted bovine articular cartilage explants, J. Orthop. Res. 23(5) (2005) 1146–1151.

[42] C. Desjardin, A. Vaiman, X. Mata, R. Legendre, J. Laubier, S.P. Kennedy, D. Laloe, E. Barrey, C. Jacques, E.P. Cribiu, Next-generation sequencing identifies equine cartilage and subchondral bone miRNAs and suggests their involvement in osteochondrosis physiopathology, BMC Genomics 15(1) (2014) 798.

[43] C. Lomas, X.D. Tang, A. Chanalaris, J. Saklatvala, T.L. Vincent, Cyclic mechanical load causes global translational arrest in articular chondrocytes: a process which is partially dependent upon PKR phosphorylation, Eur. Cell Mater. 22 (2011) 178–89.

[44] E. Assirelli, P. Caravaggi, A. Mazzotti, F. Ursini, A. Leardini, C. Belvedere, S. Neri, Location-Dependent Human Osteoarthritis Cartilage Response to Realistic Cyclic Loading: Ex-Vivo Analysis on Different Knee Compartments, Front. Bioeng. Biotechnol. 10 (2022) 862254.

[45] Z. Abusara, M. Von Kossel, W. Herzog, In Vivo Dynamic Deformation of Articular Cartilage in Intact Joints Loaded by Controlled Muscular Contractions, PLoS One 11(1) (2016) e0147547.

[46] G. Zhen, Q. Guo, Y. Li, C. Wu, S. Zhu, R. Wang, X.E. Guo, B.C. Kim, J. Huang, Y. Hu, Y. Dan, M. Wan, T. Ha, S. An, X. Cao, Mechanical stress determines the configuration of TGFβ activation in articular cartilage, Nat. Commun. 12(1) (2021) 1706.

[47] R.F. Loeser, Integrins and chondrocyte–matrix interactions in articular cartilage, Matrix Biol. 39 (2014) 11–16.

[48] A.K. Wann, N. Zuo, C.J. Haycraft, C.G. Jensen, C.A. Poole, S.R. McGlashan, M.M. Knight, Primary cilia mediate mechanotransduction through control of ATP-induced Ca2+ signaling in compressed chondrocytes, FASEB 26(4) (2012) 1663.

[49] M. Rocio Servin-Vences, M. Moroni, G.R. Lewin, K. Poole, Direct measurement of TRPV4 and PIEZO1 activity reveals multiple mechanotransduction pathways in chondrocytes, elife 6 (2017) e21074.

[50] M.-C. Choi, J. Jo, J. Park, H.K. Kang, Y. Park, NF-κB signaling pathways in osteoarthritic cartilage destruction, Cells 8(7) (2019) 734.

[51] P.M. Van Der Kraan, The changing role of TGFβ in healthy, ageing and osteoarthritic joints, Nat. Rev. Rheumatol. 13(3) (2017) 155–163.

[52] T. Pufe, A. Lemke, B. Kurz, W. Petersen, B. Tillmann, A.J. Grodzinsky, R. Mentlein, Mechanical overload induces VEGF in cartilage discs via hypoxia-inducible factor, Am. J. Pathol. 164(1) (2004) 185–192.

[53] Z. Zhao, Y. Li, M. Wang, S. Zhao, Z. Zhao, J. Fang, Mechanotransduction pathways in the regulation of cartilage chondrocyte homoeostasis, J. Cell. Mol. Med. 24(10) (2020) 5408–5419.

[54] A.J. Grodzinsky, M.E. Levenston, M. Jin, E.H. Frank, Cartilage tissue remodeling in response to mechanical forces, Annu. Rev. Biomed. Eng. 2(1) (2000) 691–713.

[55] K.W. Li, Y.H. Falcovitz, J.P. Nagrampa, A.C. Chen, L.M. Lottman, J.Y. Shyy, R.L. Sah, Mechanical compression modulates proliferation of transplanted chondrocytes, J. Orthop. Res. 18(3) (2000) 374–82.

[56] Y. Kim, H. Lee, J. Lee, W. Kim, B. Cha, Hippo signaling in mechanobiology: Mechanical control of YAP/TAZ and their roles in disease, Mechanobiology 1 (2026) 29780241261430920.

[57] E. Hergenreider, S. Heydt, K. Tréguer, T. Boettger, A.J. Horrevoets, A.M. Zeiher, M.P. Scheffer, A.S. Frangakis, X. Yin, M. Mayr, Atheroprotective communication between endothelial cells and smooth muscle cells through miRNAs, Nat. Cell Biol. 14(3) (2012) 249–256.

[58] V.G. Barauna, L.C.G. Campos, A.A. Miyakawa, J.E. Krieger, ACE as a mechanosensor to shear stress influences the control of its own regulation via phosphorylation of cytoplasmic ser1270, PLoS One 6(8) (2011) e22803.

[59] B.U. Wilke, K.K. Kummer, M.G. Leitner, M. Kress, Chloride–the underrated ion in nociceptors, Front. Neurosci. 14 (2020) 287.

