## Supplementary file for "Liposomic boundary lubrication reverses acute mechanosensitive pathways in a transcriptional study on cartilage following joint destabilization in vivo"

*Corresponding authors emails: [Linyi.zhu@kennedy.ox.ac.uk](mailto:Linyi.zhu@kennedy.ox.ac.uk); [Jacob.klein@weizmann.ac.il](mailto:Jacob.klein@weizmann.ac.il); [Tonia.vincent@kennedy.ox.ac.uk](mailto:Tonia.vincent@kennedy.ox.ac.uk).

**Estimate of the shear stress on articular cartilage surfaces in mice joints**

The relation of the shear stress σ between sliding surfaces to the contact pressure P and the effective coefficient of sliding friction μ between them is given by eq.(1):

σ = μP	(1)

We may roughly estimate this for the 11-week-old mice in our study as follows. The mean weight of such mice^1^ is ca. 26-30 gms, which is roughly 6-7 gms weight per limb ≈ 6×10^3^ dynes. If we assume a 4 mm^2^ = 4×10^-2^ cm^2^ effective cartilage contact area per joint (going by the approximate size of the mouse condyle^2^), this gives P ≈ 10^5^ dynes/cm^2^. μ values for the mouse cartilage-cartilage friction in vivo have not been directly measured, due to difficulty in eliminating extraneous dissipation modes (e.g. ligament distortion on articulation), but if we assume for cartilage-cartilage friction a value μ ≈ 10^-4^ – 10^-3^, as discussed for example in refs.^3, 4^, we find σ ≈ (10 – 100) dynes/cm^2^. This value is roughly comparable with, if somewhat higher than, the value cited by the epithelial-cell-flow study^6^ where σ ≈ 12±5 dynes/cm^2^ is estimated. We note that this is an order of magnitude comparison only as there are a number of unknown factors, apart from the uncertainty in the precise μ value. These include the possibility that the local contact pressures vary across the cartilage-cartilage contact area vary, as in human joints, where pressure variations were an order of magnitude or more across the cartilage area ^5^. In addition, the magnitude of P varies between zero – when the limb is raised – to high values when it is initially weight-bearing, and we use here the estimated mean values only. Nonetheless, we see that the estimated shear stresses in both the cartilage and the epithelial cells studies are roughly comparable.

**References:**

1. The Jackson Laboratory, Body Weight information, <https://www.jax.org/jax-mice-and-services/strain-data-sheet-pages/body-weight-chart-000664>, 2026 (accessed 14 October 2026).
2. J. Malda, J. C. de Grauw, K. E. Benders, M. J. Kik, C. H. van de Lest, L. B. Creemers, et al., ‘Of mice, men and elephants: the relation between articular cartilage thickness and body mass’, PLoS One 2013 Vol. 8 Issue 2 Pages e57683

3.	S. Jahn, J. Seror, J. Klein, Lubrication of articular cartilage. , Annu. Rev. Biomed. Eng. 18 (2016) 235-258.

4.	W. Lin, J. Klein, Recent Progress in Cartilage Lubrication, Advanced Materials 33(18) (2021) 2005513.

5.	W.A. Hodge, R.S. Fuan, K.L. Carlson, R.G. Burgess, W.H. Harris, R.W. Mann, Contact pressures in the human hip joint measured *in vivo*, Proc. Natl. Acad. Sci. USA 83 (1986) 2879-2883.

6. M.R. Maurya, S. Gupta, J.Y.-S. Li, N.E. Ajami, Z.B. Chen, J.Y.J. Shyy, S. Chien, S. Subramaniam, Longitudinal shear stress response in human endothelial cells to atheroprone and atheroprotective conditions, Proc. Natl. Acad. Sci. USA 118(4) (2021) e2023236118.

**Table S1. Genes significantly regulated in DMM-PBS compared with sham.** DESeq2, BH, adj p<0.05.

| **gene_name** | **log2FoldChange** | **pvalue** | **padj** |
| --- | --- | --- | --- |
| Epha2 | 0.728 | 1.760E-16 | 2.030E-12 |
| Plaur | 0.813 | 3.090E-16 | 2.030E-12 |
| Itprip | 0.676 | 2.210E-15 | 9.630E-12 |
| Map2k3 | 0.466 | 6.830E-12 | 2.170E-08 |
| Penk | 1.116 | 8.290E-12 | 2.170E-08 |
| Fscn1 | 1.032 | 1.080E-11 | 2.350E-08 |
| Csrnp1 | 0.813 | 1.320E-11 | 2.470E-08 |
| Hmga1 | 0.902 | 2.480E-11 | 4.050E-08 |
| Dhrs9 | 0.674 | 2.790E-11 | 4.060E-08 |
| Jun | 0.759 | 3.630E-11 | 4.750E-08 |
| Nid2 | 0.75 | 4.950E-11 | 5.900E-08 |
| Msmo1 | 0.694 | 1.970E-10 | 2.140E-07 |
| Adam8 | 0.8 | 2.270E-10 | 2.290E-07 |
| Fgf1 | 1.014 | 2.850E-10 | 2.660E-07 |
| Dusp6 | 0.536 | 4.660E-10 | 4.070E-07 |
| Pdlim4 | 0.602 | 1.730E-09 | 1.330E-06 |
| Stab1 | 1.059 | 1.670E-09 | 1.330E-06 |
| Emilin2 | 0.698 | 2.080E-09 | 1.520E-06 |
| Adamtsl2 | -0.739 | 2.400E-09 | 1.650E-06 |
| Adam19 | 0.921 | 2.730E-09 | 1.690E-06 |
| Il1b | 0.84 | 2.830E-09 | 1.690E-06 |
| Ier5 | 0.521 | 2.820E-09 | 1.690E-06 |
| Idi1 | 1.025 | 3.830E-09 | 2.180E-06 |
| Ralb | 0.349 | 6.180E-09 | 3.240E-06 |
| Rnf19b | 0.513 | 6.080E-09 | 3.240E-06 |
| Msr1 | 1.043 | 1.030E-08 | 5.200E-06 |
| Actn4 | 0.287 | 1.490E-08 | 7.240E-06 |
| Csf2rb | 0.66 | 1.770E-08 | 8.290E-06 |
| Col6a1 | 0.58 | 1.960E-08 | 8.850E-06 |
| Zswim4 | 0.543 | 2.460E-08 | 1.070E-05 |
| Rnf11 | 0.285 | 2.820E-08 | 1.150E-05 |
| Efhd2 | 0.709 | 2.770E-08 | 1.150E-05 |
| Cebpb | 0.471 | 3.530E-08 | 1.400E-05 |
| Arl4c | 0.847 | 3.900E-08 | 1.500E-05 |
| Sipa1l2 | 0.688 | 4.400E-08 | 1.600E-05 |
| Ogn | -0.723 | 4.290E-08 | 1.600E-05 |
| Ehd4 | 0.503 | 4.690E-08 | 1.660E-05 |
| Krt16 | 1.212 | 4.920E-08 | 1.700E-05 |
| Col6a2 | 0.578 | 5.730E-08 | 1.920E-05 |
| Prag1 | 0.993 | 5.920E-08 | 1.940E-05 |
| Orai1 | 0.457 | 6.420E-08 | 2.050E-05 |
| Bach1 | 0.402 | 6.680E-08 | 2.080E-05 |
| Npc1 | 0.497 | 7.990E-08 | 2.430E-05 |
| Ywhag | 0.433 | 9.130E-08 | 2.720E-05 |
| Il4ra | 0.761 | 1.240E-07 | 3.540E-05 |
| Stk40 | 0.358 | 1.230E-07 | 3.540E-05 |
| Ccr5 | 1 | 1.340E-07 | 3.730E-05 |
| Cpeb2 | 0.488 | 1.710E-07 | 4.670E-05 |
| Ldlr | 0.723 | 2.040E-07 | 5.460E-05 |
| Tubb6 | 0.644 | 2.100E-07 | 5.500E-05 |
| Cyp51 | 0.79 | 2.480E-07 | 6.380E-05 |
| Sqle | 0.769 | 2.560E-07 | 6.450E-05 |
| Diaph1 | 0.336 | 2.990E-07 | 7.250E-05 |
| Bmp6 | 0.671 | 2.960E-07 | 7.250E-05 |
| Lum | 0.555 | 3.120E-07 | 7.420E-05 |
| Zfp36l2 | 0.283 | 3.500E-07 | 8.190E-05 |
| Sat1 | 0.358 | 3.970E-07 | 8.810E-05 |
| Sema7a | 0.714 | 3.890E-07 | 8.810E-05 |
| Inhba | 0.942 | 4.000E-07 | 8.810E-05 |
| Bpifc | 0.874 | 4.040E-07 | 8.810E-05 |
| Lyz1 | 1.404 | 4.820E-07 | 1.030E-04 |
| Ckap4 | 0.316 | 6.150E-07 | 1.300E-04 |
| Sectm1b | -0.712 | 6.520E-07 | 1.360E-04 |
| Insig1 | 0.733 | 6.930E-07 | 1.420E-04 |
| Slc4a7 | 0.432 | 7.950E-07 | 1.580E-04 |
| Fzd1 | 0.607 | 7.950E-07 | 1.580E-04 |
| Rgs16 | 1.126 | 8.350E-07 | 1.630E-04 |
| Col1a1 | 0.801 | 8.870E-07 | 1.710E-04 |
| Ubtd1 | 0.406 | 9.180E-07 | 1.740E-04 |
| Tes | 0.515 | 9.820E-07 | 1.840E-04 |
| Prkdc | -0.569 | 1.090E-06 | 2.010E-04 |
| Hmgcr | 0.656 | 1.130E-06 | 2.040E-04 |
| Antxr2 | 0.418 | 1.130E-06 | 2.040E-04 |
| Spry2 | 0.796 | 1.190E-06 | 2.090E-04 |
| S100a10 | 0.697 | 1.190E-06 | 2.090E-04 |
| Gcnt2 | 0.415 | 1.280E-06 | 2.180E-04 |
| Map7d1 | 0.396 | 1.280E-06 | 2.180E-04 |
| Ttc9 | 0.618 | 1.320E-06 | 2.210E-04 |
| Dhx32 | 0.491 | 1.510E-06 | 2.500E-04 |
| Pmvk | 0.659 | 1.640E-06 | 2.690E-04 |
| Kdm6b | 0.459 | 1.690E-06 | 2.730E-04 |
| Errfi1 | 0.518 | 1.740E-06 | 2.780E-04 |
| Tnfrsf12a | 1.038 | 2.010E-06 | 3.170E-04 |
| Phlda1 | 0.534 | 2.100E-06 | 3.250E-04 |
| Trib1 | 0.381 | 2.110E-06 | 3.250E-04 |
| Fgfr3 | -0.626 | 2.170E-06 | 3.300E-04 |
| Mvd | 0.712 | 2.290E-06 | 3.450E-04 |
| Csf2rb2 | 0.844 | 2.340E-06 | 3.490E-04 |
| Iqgap1 | 0.228 | 2.380E-06 | 3.500E-04 |
| C1qtnf6 | 0.579 | 2.610E-06 | 3.740E-04 |
| Col15a1 | 0.426 | 2.640E-06 | 3.740E-04 |
| Emp1 | 0.657 | 2.640E-06 | 3.740E-04 |
| Egr2 | 1.208 | 2.660E-06 | 3.740E-04 |
| Ier3 | 0.671 | 2.690E-06 | 3.750E-04 |
| Nes | 0.427 | 2.750E-06 | 3.760E-04 |
| Smox | 0.442 | 2.760E-06 | 3.760E-04 |
| Wdr1 | 0.223 | 2.800E-06 | 3.780E-04 |
| Mapk6 | 0.451 | 2.860E-06 | 3.830E-04 |
| Vldlr | 0.519 | 2.970E-06 | 3.920E-04 |
| Treml1 | -2.151 | 3.160E-06 | 4.130E-04 |
| Col5a1 | 0.545 | 3.220E-06 | 4.180E-04 |
| Nova1 | -0.552 | 3.440E-06 | 4.410E-04 |
| Ano6 | 0.361 | 3.790E-06 | 4.820E-04 |
| Tm4sf1 | 0.649 | 4.070E-06 | 5.120E-04 |
| Fdft1 | 0.605 | 4.320E-06 | 5.380E-04 |
| Cthrc1 | 1.172 | 4.360E-06 | 5.380E-04 |
| Lrrfip1 | 0.366 | 4.500E-06 | 5.510E-04 |
| Shroom4 | 0.536 | 4.550E-06 | 5.520E-04 |
| Mmp14 | 0.501 | 4.810E-06 | 5.780E-04 |
| Sgms2 | 0.382 | 5.130E-06 | 6.110E-04 |
| Dnajc7 | -0.267 | 5.180E-06 | 6.110E-04 |
| Ccr1 | 0.575 | 5.360E-06 | 6.160E-04 |
| Oaf | 0.56 | 5.330E-06 | 6.160E-04 |
| Dusp5 | 0.526 | 5.270E-06 | 6.160E-04 |
| Wwtr1 | 0.241 | 5.620E-06 | 6.400E-04 |
| Mettl7a1 | -0.39 | 5.800E-06 | 6.550E-04 |
| Cd109 | 0.545 | 6.250E-06 | 6.990E-04 |
| Col6a3 | 0.693 | 6.330E-06 | 7.030E-04 |
| Pitpna | 0.273 | 6.550E-06 | 7.150E-04 |
| Sesn2 | 0.462 | 6.510E-06 | 7.150E-04 |
| Matn2 | 0.668 | 6.620E-06 | 7.170E-04 |
| Bpifb1 | 0.788 | 6.990E-06 | 7.320E-04 |
| Msn | 0.276 | 6.900E-06 | 7.320E-04 |
| Klhdc8a | 1.162 | 6.960E-06 | 7.320E-04 |
| Osm | 0.721 | 6.830E-06 | 7.320E-04 |
| Smad7 | 0.35 | 7.120E-06 | 7.400E-04 |
| Olfml3 | 0.417 | 7.460E-06 | 7.690E-04 |
| Fam76b | -0.351 | 7.790E-06 | 7.910E-04 |
| Hoxa9 | -0.488 | 7.810E-06 | 7.910E-04 |
| Chd7 | 0.491 | 7.850E-06 | 7.910E-04 |
| Ier2 | 0.501 | 8.340E-06 | 8.340E-04 |
| Tgfbi | 0.774 | 8.480E-06 | 8.410E-04 |
| Ptprj | 0.32 | 8.610E-06 | 8.480E-04 |
| Creb3l1 | 0.375 | 8.720E-06 | 8.520E-04 |
| Ilf2 | -0.26 | 8.950E-06 | 8.680E-04 |
| Hmgcs1 | 0.531 | 9.060E-06 | 8.730E-04 |
| Rbms1 | 0.273 | 9.240E-06 | 8.830E-04 |
| Mafb | 0.496 | 9.950E-06 | 9.370E-04 |
| Gm17455 | 0.477 | 9.890E-06 | 9.370E-04 |
| Gpr153 | 0.66 | 1.060E-05 | 9.950E-04 |
| Dll4 | 1.434 | 1.070E-05 | 9.970E-04 |
| Gpc1 | 0.343 | 1.100E-05 | 1.011E-03 |
| Cryab | 1.176 | 1.110E-05 | 1.012E-03 |
| Cux1 | 0.231 | 1.110E-05 | 1.012E-03 |
| Trem1 | 0.582 | 1.140E-05 | 1.030E-03 |
| Hsd17b7 | 0.733 | 1.200E-05 | 1.073E-03 |
| Cmip | 0.305 | 1.270E-05 | 1.131E-03 |
| Rbm12b1 | -0.653 | 1.280E-05 | 1.131E-03 |
| Smtn | 0.458 | 1.300E-05 | 1.139E-03 |
| Col1a2 | 0.623 | 1.330E-05 | 1.162E-03 |
| Nradd | -0.947 | 1.370E-05 | 1.188E-03 |
| Klf16 | 0.456 | 1.490E-05 | 1.281E-03 |
| Cbr2 | 0.904 | 1.510E-05 | 1.289E-03 |
| Pi4k2a | 0.322 | 1.520E-05 | 1.289E-03 |
| Lss | 0.717 | 1.540E-05 | 1.299E-03 |
| Acvrl1 | 0.614 | 1.590E-05 | 1.330E-03 |
| Tnfrsf10b | 0.646 | 1.590E-05 | 1.330E-03 |
| Tfpi2 | 1.449 | 1.620E-05 | 1.345E-03 |
| Epb41l1 | 0.644 | 1.640E-05 | 1.350E-03 |
| Acly | 0.512 | 1.860E-05 | 1.509E-03 |
| Cd276 | 0.482 | 1.850E-05 | 1.509E-03 |
| Rtn4 | 0.46 | 1.870E-05 | 1.513E-03 |
| Cdh5 | 0.922 | 1.980E-05 | 1.590E-03 |
| Klf2 | 0.56 | 2.010E-05 | 1.608E-03 |
| Fcrls | 1.581 | 2.050E-05 | 1.617E-03 |
| Mark1 | 0.622 | 2.050E-05 | 1.617E-03 |
| Chic2 | 0.289 | 2.130E-05 | 1.667E-03 |
| Ccbe1 | 1.607 | 2.280E-05 | 1.774E-03 |
| Plekhg4 | 1.947 | 2.310E-05 | 1.793E-03 |
| Sh3kbp1 | 0.298 | 2.460E-05 | 1.898E-03 |
| Pltp | 0.729 | 2.590E-05 | 1.978E-03 |
| Jag1 | 0.46 | 2.600E-05 | 1.978E-03 |
| Twist1 | 0.394 | 2.640E-05 | 1.986E-03 |
| Gp5 | -2.154 | 2.640E-05 | 1.986E-03 |
| Fosb | 2.315 | 2.730E-05 | 2.042E-03 |
| Stac2 | 1.125 | 3.030E-05 | 2.254E-03 |
| Col10a1 | 0.471 | 3.050E-05 | 2.257E-03 |
| Cbx7 | -0.464 | 3.070E-05 | 2.257E-03 |
| Slc26a8 | -1.406 | 3.120E-05 | 2.282E-03 |
| Tgfb1 | 0.331 | 3.160E-05 | 2.297E-03 |
| Itgav | 0.304 | 3.250E-05 | 2.350E-03 |
| Rgs2 | 0.509 | 3.320E-05 | 2.392E-03 |
| Ace | 0.47 | 3.370E-05 | 2.414E-03 |
| Slc11a1 | 0.678 | 3.390E-05 | 2.414E-03 |
| Itga6 | 0.494 | 3.420E-05 | 2.419E-03 |
| Ccn1 | 0.4 | 3.550E-05 | 2.489E-03 |
| Vps37b | 0.398 | 3.540E-05 | 2.489E-03 |
| Tnfrsf23 | 0.516 | 3.710E-05 | 2.586E-03 |
| Cmc4 | -0.942 | 3.750E-05 | 2.601E-03 |
| Stx6 | 0.257 | 3.790E-05 | 2.608E-03 |
| Orai2 | 0.418 | 3.800E-05 | 2.608E-03 |
| Slc7a8 | 1.279 | 3.850E-05 | 2.624E-03 |
| Egr1 | 0.741 | 3.950E-05 | 2.677E-03 |
| Arf3 | 0.172 | 4.240E-05 | 2.863E-03 |
| Serpinh1 | 0.258 | 4.410E-05 | 2.959E-03 |
| Loxl2 | 0.443 | 4.640E-05 | 3.099E-03 |
| Rab3gap2 | 0.316 | 4.780E-05 | 3.176E-03 |
| Coro1c | 0.509 | 4.830E-05 | 3.195E-03 |
| Mpig6b | -2.179 | 4.860E-05 | 3.201E-03 |
| Rhoc | 0.255 | 4.950E-05 | 3.241E-03 |
| Lilrb4b | 0.471 | 5.050E-05 | 3.292E-03 |
| Pcdh1 | 1.061 | 5.150E-05 | 3.336E-03 |
| Acsl3 | 0.308 | 5.190E-05 | 3.350E-03 |
| Ptch1 | -0.477 | 5.390E-05 | 3.459E-03 |
| Nudt3 | 0.305 | 5.470E-05 | 3.476E-03 |
| Ctdp1 | 0.312 | 5.470E-05 | 3.476E-03 |
| Folr2 | 0.927 | 5.620E-05 | 3.554E-03 |
| Cdkn1a | 0.393 | 5.980E-05 | 3.749E-03 |
| Mill2 | -0.537 | 5.960E-05 | 3.749E-03 |
| Lvrn | -0.47 | 6.210E-05 | 3.872E-03 |
| Wnt7b | 2.027 | 6.480E-05 | 4.019E-03 |
| Fermt2 | 0.284 | 6.510E-05 | 4.022E-03 |
| Upf3b | -0.37 | 6.650E-05 | 4.074E-03 |
| Rap2a | 0.421 | 6.660E-05 | 4.074E-03 |
| Slc6a4 | -1.822 | 6.790E-05 | 4.138E-03 |
| Clec4d | 0.593 | 6.940E-05 | 4.206E-03 |
| Zfp950 | -0.47 | 7.030E-05 | 4.240E-03 |
| Clec4n | 0.838 | 7.140E-05 | 4.287E-03 |
| Pals2 | 0.351 | 7.390E-05 | 4.420E-03 |
| Wnt11 | 0.485 | 7.500E-05 | 4.449E-03 |
| Txnrd1 | 0.221 | 7.540E-05 | 4.449E-03 |
| Mpz | 5.06 | 7.530E-05 | 4.449E-03 |
| Entpd1 | 0.602 | 7.960E-05 | 4.673E-03 |
| Itga2b | -0.937 | 8.100E-05 | 4.738E-03 |
| Septin11 | 0.372 | 8.490E-05 | 4.941E-03 |
| Pdgfb | 0.741 | 8.560E-05 | 4.961E-03 |
| Dbn1 | 0.506 | 8.740E-05 | 5.044E-03 |
| Msh5 | -1.286 | 8.860E-05 | 5.092E-03 |
| Oasl2 | 0.74 | 9.080E-05 | 5.185E-03 |
| Gcnt1 | 0.445 | 9.110E-05 | 5.185E-03 |
| Rnpc3 | -0.417 | 9.330E-05 | 5.287E-03 |
| Kif1a | 1.347 | 9.670E-05 | 5.461E-03 |
| Tnfrsf1b | 0.583 | 1.050E-04 | 5.921E-03 |
| Ehd1 | 0.455 | 1.080E-04 | 6.023E-03 |
| Aqp3 | 1.727 | 1.090E-04 | 6.050E-03 |
| Tns3 | 0.322 | 1.090E-04 | 6.065E-03 |
| Serpina1e | -0.537 | 1.100E-04 | 6.082E-03 |
| Zdhhc9 | 0.266 | 1.120E-04 | 6.143E-03 |
| Sphk1 | 0.504 | 1.120E-04 | 6.143E-03 |
| Itgb1 | 0.206 | 1.150E-04 | 6.250E-03 |
| Bdkrb2 | 0.864 | 1.190E-04 | 6.490E-03 |
| Ubxn2b | -0.42 | 1.200E-04 | 6.502E-03 |
| Plod3 | 0.289 | 1.210E-04 | 6.506E-03 |
| Dhcr24 | 0.64 | 1.220E-04 | 6.564E-03 |
| Aldh1a3 | 0.342 | 1.250E-04 | 6.657E-03 |
| Fdps | 0.611 | 1.250E-04 | 6.657E-03 |
| Fos | 1.779 | 1.290E-04 | 6.862E-03 |
| Itga5 | 0.464 | 1.320E-04 | 6.947E-03 |
| Cav1 | 0.537 | 1.320E-04 | 6.947E-03 |
| Tiam2 | 0.362 | 1.340E-04 | 7.028E-03 |
| Mex3c | 0.313 | 1.500E-04 | 7.844E-03 |
| Fmnl2 | 0.452 | 1.550E-04 | 8.055E-03 |
| Basp1 | 0.773 | 1.570E-04 | 8.085E-03 |
| Junb | 0.49 | 1.570E-04 | 8.085E-03 |
| Prim1 | -0.668 | 1.590E-04 | 8.148E-03 |
| Mmp12 | 1.69 | 1.620E-04 | 8.302E-03 |
| Cgref1 | 0.386 | 1.650E-04 | 8.325E-03 |
| Arf6 | 0.308 | 1.650E-04 | 8.325E-03 |
| Cbx6 | -0.365 | 1.640E-04 | 8.325E-03 |
| Rnf149 | 0.464 | 1.730E-04 | 8.697E-03 |
| Clec11a | 0.326 | 1.740E-04 | 8.747E-03 |
| Dock4 | 0.791 | 1.770E-04 | 8.864E-03 |
| Prune2 | 0.952 | 1.790E-04 | 8.894E-03 |
| Bzw1 | 0.271 | 1.860E-04 | 9.211E-03 |
| Slfn5 | 0.774 | 1.900E-04 | 9.374E-03 |
| Ccdc77 | -0.475 | 1.910E-04 | 9.387E-03 |
| Glis1 | 0.929 | 1.920E-04 | 9.434E-03 |
| Cd248 | 1.085 | 1.950E-04 | 9.527E-03 |
| Aacs | 0.347 | 2.020E-04 | 9.734E-03 |
| Itgax | 0.866 | 2.000E-04 | 9.734E-03 |
| Gnaz | -1.412 | 2.010E-04 | 9.734E-03 |
| H2az2 | -0.294 | 2.020E-04 | 9.734E-03 |
| Galnt1 | 0.255 | 2.060E-04 | 9.901E-03 |
| Ttyh1 | -1.509 | 2.070E-04 | 9.904E-03 |
| Rab5if | 0.261 | 2.150E-04 | 1.021E-02 |
| Glipr2 | 0.542 | 2.150E-04 | 1.021E-02 |
| Nid1 | 0.601 | 2.210E-04 | 1.027E-02 |
| Pttg1ip | 0.166 | 2.210E-04 | 1.027E-02 |
| Nabp1 | 0.574 | 2.180E-04 | 1.027E-02 |
| Rap2b | 0.587 | 2.210E-04 | 1.027E-02 |
| Ppp1r9b | 0.202 | 2.190E-04 | 1.027E-02 |
| Slc35e4 | 0.294 | 2.170E-04 | 1.027E-02 |
| Gpr35 | 0.837 | 2.230E-04 | 1.031E-02 |
| C2cd3 | -0.342 | 2.240E-04 | 1.032E-02 |
| Olfm1 | 0.323 | 2.280E-04 | 1.047E-02 |
| Vasn | 0.344 | 2.310E-04 | 1.059E-02 |
| Oas1a | 1.192 | 2.320E-04 | 1.059E-02 |
| Cd200r1 | 0.964 | 2.370E-04 | 1.070E-02 |
| B4galt1 | 0.332 | 2.350E-04 | 1.070E-02 |
| Zfp36 | 0.466 | 2.370E-04 | 1.070E-02 |
| Pdlim7 | 0.306 | 2.390E-04 | 1.075E-02 |
| Evc | -0.454 | 2.530E-04 | 1.135E-02 |
| Lrrc8d | 0.294 | 2.540E-04 | 1.135E-02 |
| Alg1 | -0.305 | 2.570E-04 | 1.140E-02 |
| Gpr4 | 1.162 | 2.570E-04 | 1.140E-02 |
| Rac1 | 0.178 | 2.610E-04 | 1.153E-02 |
| Klhl40 | 2.396 | 2.620E-04 | 1.153E-02 |
| Cab39l | -0.247 | 2.630E-04 | 1.157E-02 |
| Clic1 | 0.342 | 2.690E-04 | 1.176E-02 |
| Tubb1 | -1.65 | 2.690E-04 | 1.176E-02 |
| Slc9a5 | 0.782 | 2.770E-04 | 1.206E-02 |
| Tnfrsf11a | 0.819 | 2.790E-04 | 1.209E-02 |
| Fam89a | 0.458 | 2.970E-04 | 1.284E-02 |
| Il1rap | 0.457 | 3.010E-04 | 1.291E-02 |
| Colec10 | 2.304 | 3.010E-04 | 1.291E-02 |
| Tmem260 | -0.305 | 3.110E-04 | 1.329E-02 |
| Csf1r | 0.596 | 3.140E-04 | 1.342E-02 |
| Hbegf | 0.381 | 3.216E-04 | 1.356E-02 |
| Fcgr2b | 0.587 | 3.190E-04 | 1.356E-02 |
| Tpd52 | 0.449 | 3.230E-04 | 1.356E-02 |
| Hspg2 | 0.464 | 3.230E-04 | 1.356E-02 |
| Serpine1 | 0.704 | 3.210E-04 | 1.356E-02 |
| Loxl1 | 0.753 | 3.300E-04 | 1.381E-02 |
| Plp2 | 0.324 | 3.320E-04 | 1.383E-02 |
| Sox9 | 0.406 | 3.350E-04 | 1.388E-02 |
| Ggt5 | 0.67 | 3.350E-04 | 1.388E-02 |
| Sox17 | 1.432 | 3.360E-04 | 1.388E-02 |
| Elk3 | 0.339 | 3.390E-04 | 1.397E-02 |
| Ndel1 | 0.237 | 3.500E-04 | 1.429E-02 |
| Gna13 | 0.227 | 3.500E-04 | 1.429E-02 |
| Tbc1d1 | 0.331 | 3.510E-04 | 1.429E-02 |
| Zfp846 | -0.583 | 3.510E-04 | 1.429E-02 |
| Cdk17 | 0.316 | 3.580E-04 | 1.450E-02 |
| Capg | 0.423 | 3.660E-04 | 1.478E-02 |
| Ppm1j | 0.635 | 3.690E-04 | 1.483E-02 |
| Mmp3 | 0.625 | 3.680E-04 | 1.483E-02 |
| Postn | 1.436 | 3.720E-04 | 1.488E-02 |
| Dusp7 | 0.224 | 3.800E-04 | 1.511E-02 |
| Cytl1 | -0.456 | 3.790E-04 | 1.511E-02 |
| Mpl | -1.792 | 3.820E-04 | 1.515E-02 |
| Mdfi | 0.299 | 3.850E-04 | 1.518E-02 |
| Selenbp1 | -0.555 | 3.840E-04 | 1.518E-02 |
| Fbxw11 | 0.23 | 3.910E-04 | 1.536E-02 |
| Rab31 | 0.252 | 3.920E-04 | 1.536E-02 |
| Rara | 0.32 | 4.120E-04 | 1.610E-02 |
| Gpx7 | 0.304 | 4.270E-04 | 1.658E-02 |
| Cavin3 | 0.327 | 4.270E-04 | 1.658E-02 |
| Ablim1 | -0.331 | 4.310E-04 | 1.670E-02 |
| C3ar1 | 1.073 | 4.360E-04 | 1.682E-02 |
| Kantr | -0.378 | 4.370E-04 | 1.682E-02 |
| Serpinf1 | 0.59 | 4.390E-04 | 1.685E-02 |
| Plpp3 | 0.494 | 4.410E-04 | 1.689E-02 |
| S1pr1 | 0.285 | 4.440E-04 | 1.697E-02 |
| Pnisr | -0.37 | 4.510E-04 | 1.718E-02 |
| Wdfy2 | 0.251 | 4.650E-04 | 1.765E-02 |
| Nxpe3 | -0.586 | 4.680E-04 | 1.771E-02 |
| Luc7l2 | -0.25 | 4.720E-04 | 1.781E-02 |
| Snx9 | 0.231 | 4.860E-04 | 1.810E-02 |
| Adam23 | 1.716 | 4.810E-04 | 1.810E-02 |
| Zmym3 | -0.364 | 4.890E-04 | 1.810E-02 |
| Bbs2 | -0.405 | 4.850E-04 | 1.810E-02 |
| Oas2 | 1.058 | 4.870E-04 | 1.810E-02 |
| Serpina1a | -0.396 | 4.890E-04 | 1.810E-02 |
| Tia1 | -0.416 | 4.880E-04 | 1.810E-02 |
| Zfp638 | -0.221 | 4.920E-04 | 1.816E-02 |
| Sh2d5 | 0.567 | 4.960E-04 | 1.826E-02 |
| Xndc1 | -0.755 | 5.050E-04 | 1.851E-02 |
| Pik3ip1 | -0.325 | 5.080E-04 | 1.859E-02 |
| Anxa11 | 0.2 | 5.210E-04 | 1.899E-02 |
| Myh9 | 0.256 | 5.250E-04 | 1.899E-02 |
| Czib | -0.278 | 5.230E-04 | 1.899E-02 |
| Dkk3 | -0.632 | 5.240E-04 | 1.899E-02 |
| Fem1b | 0.243 | 5.370E-04 | 1.937E-02 |
| Ppbp | -1.452 | 5.400E-04 | 1.943E-02 |
| Esam | 0.728 | 5.430E-04 | 1.943E-02 |
| Akap12 | 0.704 | 5.420E-04 | 1.943E-02 |
| Pla2g2e | 1.468 | 5.480E-04 | 1.954E-02 |
| Filip1l | 0.802 | 5.530E-04 | 1.968E-02 |
| Tcea2 | -0.717 | 5.580E-04 | 1.982E-02 |
| Fchsd2 | -0.321 | 5.610E-04 | 1.984E-02 |
| Emilin1 | 0.351 | 5.650E-04 | 1.995E-02 |
| Mtss1 | 0.387 | 5.810E-04 | 2.033E-02 |
| Nfatc2 | 0.779 | 5.810E-04 | 2.033E-02 |
| Ccl7 | 1.193 | 5.820E-04 | 2.033E-02 |
| A630001G21Rik | -0.639 | 5.820E-04 | 2.033E-02 |
| Frmd4a | 0.587 | 5.840E-04 | 2.033E-02 |
| Tln1 | 0.218 | 5.890E-04 | 2.046E-02 |
| Lrrc59 | 0.278 | 6.030E-04 | 2.091E-02 |
| Cbx5 | -0.261 | 6.210E-04 | 2.145E-02 |
| Col5a3 | 1.551 | 6.270E-04 | 2.158E-02 |
| Snrnp70 | -0.297 | 6.280E-04 | 2.158E-02 |
| Git1 | 0.318 | 6.310E-04 | 2.163E-02 |
| Syn1 | 0.789 | 6.420E-04 | 2.186E-02 |
| Kdm7a | 0.239 | 6.420E-04 | 2.186E-02 |
| Klhl21 | 0.404 | 6.430E-04 | 2.186E-02 |
| Smarcc2 | -0.242 | 6.460E-04 | 2.193E-02 |
| Egr3 | 0.262 | 6.510E-04 | 2.198E-02 |
| Gprasp1 | -0.355 | 6.500E-04 | 2.198E-02 |
| Nlrp3 | 0.639 | 6.560E-04 | 2.207E-02 |
| Tspan7 | 1.072 | 6.630E-04 | 2.227E-02 |
| Ccdc62 | -0.659 | 6.670E-04 | 2.234E-02 |
| Arf2 | 0.26 | 6.750E-04 | 2.253E-02 |
| Anxa2 | 0.297 | 6.780E-04 | 2.260E-02 |
| Pde3a | -0.347 | 6.840E-04 | 2.275E-02 |
| Acvr1 | 0.263 | 6.940E-04 | 2.295E-02 |
| Hdac1 | -0.25 | 6.930E-04 | 2.295E-02 |
| Igfbp3 | 0.582 | 7.010E-04 | 2.306E-02 |
| Tmem119 | 0.462 | 7.000E-04 | 2.306E-02 |
| Ift80 | -0.296 | 7.110E-04 | 2.329E-02 |
| Zranb2 | -0.188 | 7.100E-04 | 2.329E-02 |
| Piezo1 | 0.426 | 7.230E-04 | 2.354E-02 |
| Lamc1 | 0.405 | 7.240E-04 | 2.354E-02 |
| Orc6 | -0.525 | 7.240E-04 | 2.354E-02 |
| Gpc4 | 0.325 | 7.270E-04 | 2.356E-02 |
| Ppic | 0.285 | 7.350E-04 | 2.377E-02 |
| Luc7l3 | -0.227 | 7.390E-04 | 2.385E-02 |
| Elovl1 | 0.24 | 7.410E-04 | 2.385E-02 |
| Ywhaz | 0.196 | 7.520E-04 | 2.415E-02 |
| Rtel1 | -0.357 | 7.590E-04 | 2.432E-02 |
| Ddx11 | -0.59 | 7.640E-04 | 2.442E-02 |
| Clcc1 | -0.277 | 7.850E-04 | 2.496E-02 |
| Slc31a1 | 0.238 | 7.830E-04 | 2.496E-02 |
| Lrig3 | -0.3 | 7.960E-04 | 2.520E-02 |
| Slc15a3 | 0.655 | 7.950E-04 | 2.520E-02 |
| Sh3pxd2b | 0.542 | 8.040E-04 | 2.537E-02 |
| Lrig1 | 0.384 | 8.190E-04 | 2.579E-02 |
| Noct | 0.612 | 8.250E-04 | 2.586E-02 |
| Gm5678 | 1.137 | 8.250E-04 | 2.586E-02 |
| Mospd2 | 0.277 | 8.280E-04 | 2.588E-02 |
| Tdrd3 | -0.267 | 8.340E-04 | 2.601E-02 |
| Fstl3 | 0.702 | 8.490E-04 | 2.639E-02 |
| Rad23b | 0.171 | 8.560E-04 | 2.639E-02 |
| Pvr | 0.239 | 8.560E-04 | 2.639E-02 |
| Igsf3 | 0.474 | 8.530E-04 | 2.639E-02 |
| Tuba1c | 0.263 | 8.530E-04 | 2.639E-02 |
| Xpr1 | 0.193 | 8.740E-04 | 2.688E-02 |
| C5ar1 | 0.587 | 8.800E-04 | 2.697E-02 |
| Abl2 | 0.377 | 8.840E-04 | 2.704E-02 |
| Hr | 0.395 | 8.920E-04 | 2.717E-02 |
| Plk3 | 0.364 | 8.940E-04 | 2.717E-02 |
| Marcks | 0.451 | 8.920E-04 | 2.717E-02 |
| Mtf2 | -0.298 | 9.070E-04 | 2.749E-02 |
| Hapln1 | 0.322 | 9.180E-04 | 2.778E-02 |
| Ccnyl1 | 0.303 | 9.210E-04 | 2.778E-02 |
| Gjb4 | 1.771 | 9.240E-04 | 2.778E-02 |
| Zfp329 | -0.407 | 9.250E-04 | 2.778E-02 |
| Cyth1 | 0.291 | 9.310E-04 | 2.785E-02 |
| Niban2 | 0.222 | 9.310E-04 | 2.785E-02 |
| Slfn4 | 0.507 | 9.440E-04 | 2.797E-02 |
| Plxna2 | 0.448 | 9.430E-04 | 2.797E-02 |
| Gnb1 | 0.149 | 9.440E-04 | 2.797E-02 |
| Cys1 | -0.694 | 9.410E-04 | 2.797E-02 |
| Col5a2 | 0.314 | 9.790E-04 | 2.894E-02 |
| Bbs1 | -0.475 | 9.830E-04 | 2.899E-02 |
| Upp1 | 0.515 | 1.004E-03 | 2.948E-02 |
| Hdc | 0.575 | 1.004E-03 | 2.948E-02 |
| Ybey | -0.826 | 1.015E-03 | 2.975E-02 |
| Btg3 | 0.222 | 1.031E-03 | 3.007E-02 |
| Rbm47 | 0.782 | 1.030E-03 | 3.007E-02 |
| Cyth2 | 0.246 | 1.036E-03 | 3.015E-02 |
| Chdh | -0.529 | 1.042E-03 | 3.024E-02 |
| Pgd | 0.188 | 1.057E-03 | 3.064E-02 |
| 9930104L06Rik | -0.35 | 1.068E-03 | 3.088E-02 |
| Arc | 1.048 | 1.086E-03 | 3.126E-02 |
| Fasn | 0.484 | 1.087E-03 | 3.126E-02 |
| Fam104a | 0.221 | 1.089E-03 | 3.126E-02 |
| Tnfsf14 | 0.71 | 1.095E-03 | 3.132E-02 |
| Ptgfrn | 0.564 | 1.093E-03 | 3.132E-02 |
| Kdr | 0.686 | 1.099E-03 | 3.136E-02 |
| Hnrnpm | -0.157 | 1.104E-03 | 3.143E-02 |
| Gli1 | -0.566 | 1.110E-03 | 3.153E-02 |
| Nrp1 | 0.477 | 1.113E-03 | 3.156E-02 |
| Syce2 | -1.075 | 1.119E-03 | 3.164E-02 |
| Zmat1 | -0.454 | 1.135E-03 | 3.203E-02 |
| Bcas2 | -0.215 | 1.139E-03 | 3.208E-02 |
| F11r | 0.728 | 1.149E-03 | 3.228E-02 |
| Angpt2 | 1.003 | 1.162E-03 | 3.260E-02 |
| Tatdn3 | -0.599 | 1.167E-03 | 3.266E-02 |
| Hao1 | 1.084 | 1.169E-03 | 3.266E-02 |
| Lrif1 | -0.354 | 1.179E-03 | 3.278E-02 |
| Zkscan7 | -0.541 | 1.179E-03 | 3.278E-02 |
| Clec1b | -1.541 | 1.190E-03 | 3.302E-02 |
| Ttc14 | -0.416 | 1.202E-03 | 3.328E-02 |
| Cxcl2 | 0.524 | 1.209E-03 | 3.340E-02 |
| Akt1 | 0.158 | 1.217E-03 | 3.355E-02 |
| Fads2 | 0.482 | 1.224E-03 | 3.366E-02 |
| Pofut2 | 0.198 | 1.239E-03 | 3.387E-02 |
| Cdk14 | 0.425 | 1.244E-03 | 3.387E-02 |
| Mmp2 | 0.715 | 1.235E-03 | 3.387E-02 |
| Ppox | -0.496 | 1.241E-03 | 3.387E-02 |
| Serpina1d | -0.435 | 1.242E-03 | 3.387E-02 |
| Cd44 | 0.381 | 1.252E-03 | 3.396E-02 |
| Nipal1 | 0.924 | 1.251E-03 | 3.396E-02 |
| Etnppl | -0.588 | 1.260E-03 | 3.409E-02 |
| Adat1 | -0.585 | 1.266E-03 | 3.418E-02 |
| Kifc3 | 0.306 | 1.277E-03 | 3.432E-02 |
| Cd300ld | 0.579 | 1.279E-03 | 3.432E-02 |
| Cltb | 0.291 | 1.275E-03 | 3.432E-02 |
| Tjp2 | 0.413 | 1.294E-03 | 3.464E-02 |
| Adam12 | 1.085 | 1.296E-03 | 3.464E-02 |
| Por | 0.48 | 1.300E-03 | 3.466E-02 |
| Zfp101 | -0.513 | 1.310E-03 | 3.486E-02 |
| Wdcp | -0.426 | 1.316E-03 | 3.497E-02 |
| Ipo13 | 0.368 | 1.322E-03 | 3.504E-02 |
| Pxdn | 1 | 1.326E-03 | 3.507E-02 |
| Uros | -0.559 | 1.337E-03 | 3.529E-02 |
| Socs2 | 0.352 | 1.346E-03 | 3.529E-02 |
| Ank | 0.397 | 1.342E-03 | 3.529E-02 |
| Gstt2 | -0.513 | 1.347E-03 | 3.529E-02 |
| Apold1 | 0.948 | 1.343E-03 | 3.529E-02 |
| Csf1 | 0.546 | 1.357E-03 | 3.545E-02 |
| Adamts18 | -0.505 | 1.359E-03 | 3.545E-02 |
| Dipk1a | -0.398 | 1.370E-03 | 3.563E-02 |
| Chst2 | 0.52 | 1.374E-03 | 3.563E-02 |
| Ppp6r2 | -0.296 | 1.372E-03 | 3.563E-02 |
| Ppil4 | -0.219 | 1.378E-03 | 3.567E-02 |
| Arg2 | 0.637 | 1.390E-03 | 3.590E-02 |
| Acat2 | 0.491 | 1.408E-03 | 3.625E-02 |
| Ppp1r18 | 0.267 | 1.409E-03 | 3.625E-02 |
| Mical2 | 0.843 | 1.434E-03 | 3.677E-02 |
| Sirpb1b | 0.941 | 1.435E-03 | 3.677E-02 |
| Slfn1 | 0.597 | 1.449E-03 | 3.707E-02 |
| Tie1 | 0.849 | 1.457E-03 | 3.719E-02 |
| Zfp738 | -0.428 | 1.461E-03 | 3.723E-02 |
| Nr4a3 | 0.76 | 1.477E-03 | 3.742E-02 |
| Dvl1 | 0.233 | 1.473E-03 | 3.742E-02 |
| Tmem26 | 1.328 | 1.476E-03 | 3.742E-02 |
| Rbm5 | -0.209 | 1.503E-03 | 3.799E-02 |
| Klf4 | 0.398 | 1.519E-03 | 3.833E-02 |
| F2rl2 | -1.163 | 1.535E-03 | 3.858E-02 |
| Zmym6 | -0.388 | 1.532E-03 | 3.858E-02 |
| Rab35 | 0.201 | 1.543E-03 | 3.864E-02 |
| Wnk4 | -0.313 | 1.541E-03 | 3.864E-02 |
| Ankrd16 | -0.288 | 1.561E-03 | 3.901E-02 |
| Nfatc1 | 0.268 | 1.568E-03 | 3.910E-02 |
| Acot7 | 0.289 | 1.582E-03 | 3.939E-02 |
| Hars2 | -0.294 | 1.599E-03 | 3.967E-02 |
| Irx3 | 0.239 | 1.597E-03 | 3.967E-02 |
| Dll1 | 0.618 | 1.606E-03 | 3.976E-02 |
| Psd | -0.42 | 1.611E-03 | 3.980E-02 |
| Zeb2 | 0.48 | 1.614E-03 | 3.981E-02 |
| Ncs1 | 0.537 | 1.637E-03 | 4.030E-02 |
| Igsf9b | 0.869 | 1.656E-03 | 4.062E-02 |
| Gm17655 | -1.216 | 1.655E-03 | 4.062E-02 |
| Gp6 | -2.195 | 1.669E-03 | 4.085E-02 |
| Timp1 | 0.563 | 1.688E-03 | 4.124E-02 |
| Slc25a1 | 0.302 | 1.696E-03 | 4.130E-02 |
| Wnt5a | 0.92 | 1.697E-03 | 4.130E-02 |
| Metrnl | 0.344 | 1.703E-03 | 4.131E-02 |
| Sfn | 0.772 | 1.701E-03 | 4.131E-02 |
| Papss2 | 0.299 | 1.729E-03 | 4.183E-02 |
| Fam180a | 1.004 | 1.738E-03 | 4.183E-02 |
| Zfand2a | 0.276 | 1.735E-03 | 4.183E-02 |
| Zfp512 | -0.265 | 1.737E-03 | 4.183E-02 |
| Tmbim1 | 0.277 | 1.742E-03 | 4.185E-02 |
| Cyfip1 | 0.248 | 1.766E-03 | 4.197E-02 |
| Col4a1 | 0.78 | 1.758E-03 | 4.197E-02 |
| Htr2a | 1.273 | 1.763E-03 | 4.197E-02 |
| Klf10 | 0.299 | 1.760E-03 | 4.197E-02 |
| Tns1 | 0.378 | 1.765E-03 | 4.197E-02 |
| Mfhas1 | 0.417 | 1.766E-03 | 4.197E-02 |
| Qsox1 | 0.216 | 1.779E-03 | 4.220E-02 |
| Eaf1 | 0.224 | 1.797E-03 | 4.256E-02 |
| Prep | 0.266 | 1.805E-03 | 4.266E-02 |
| Pim1 | 0.238 | 1.808E-03 | 4.266E-02 |
| Ccl6 | 0.756 | 1.817E-03 | 4.269E-02 |
| Ipo5 | 0.289 | 1.819E-03 | 4.269E-02 |
| Col4a2 | 0.503 | 1.814E-03 | 4.269E-02 |
| Hsd17b12 | 0.224 | 1.829E-03 | 4.271E-02 |
| Cd59a | -0.41 | 1.830E-03 | 4.271E-02 |
| Fhod3 | 1.398 | 1.833E-03 | 4.271E-02 |
| Gcnt4 | 0.731 | 1.823E-03 | 4.271E-02 |
| Akap8l | -0.311 | 1.838E-03 | 4.275E-02 |
| Cap1 | 0.233 | 1.852E-03 | 4.300E-02 |
| P2rx1 | -1.407 | 1.870E-03 | 4.335E-02 |
| Ssr2 | 0.174 | 1.903E-03 | 4.403E-02 |
| Col3a1 | 1.051 | 1.944E-03 | 4.490E-02 |
| Hs2st1 | 0.289 | 1.953E-03 | 4.504E-02 |
| Pank3 | 0.196 | 1.970E-03 | 4.527E-02 |
| Matr3 | -0.161 | 1.970E-03 | 4.527E-02 |
| Thsd4 | -0.445 | 1.985E-03 | 4.552E-02 |
| Tlr13 | 0.561 | 1.993E-03 | 4.563E-02 |
| Myadm | 0.305 | 2.013E-03 | 4.601E-02 |
| Cd14 | 0.334 | 2.029E-03 | 4.629E-02 |
| Aldh3a1 | -0.59 | 2.038E-03 | 4.640E-02 |
| Agpat4 | 0.403 | 2.041E-03 | 4.640E-02 |
| Lamb1 | 1.122 | 2.066E-03 | 4.689E-02 |
| Cdv3 | 0.24 | 2.072E-03 | 4.694E-02 |
| H2-Q10 | 0.604 | 2.091E-03 | 4.729E-02 |
| Impact | -0.31 | 2.134E-03 | 4.819E-02 |
| Dync2i2 | -0.385 | 2.154E-03 | 4.841E-02 |
| Eml1 | 0.321 | 2.155E-03 | 4.841E-02 |
| Pms2 | -0.434 | 2.151E-03 | 4.841E-02 |
| Naip2 | 0.542 | 2.172E-03 | 4.870E-02 |
| Slc22a4 | 0.411 | 2.200E-03 | 4.926E-02 |
| Fkbp1a | 0.24 | 2.207E-03 | 4.932E-02 |
| Zfp692 | -0.389 | 2.221E-03 | 4.954E-02 |
| Rbmx | -0.252 | 2.230E-03 | 4.967E-02 |
| Pcolce | 0.322 | 2.236E-03 | 4.972E-02 |
| Map1b | 0.423 | 2.251E-03 | 4.993E-02 |
| mt-Nd5 | 0.688 | 2.253E-03 | 4.993E-02 |

**Table S2. Significant regulated pathways by gene enrichment analysis (Hallmark) of DMM-PBS vs sham. FGSEA analysis, BH adj. p < 0.05.**

| **pathway** | **padj** | **NES** | **size** |
| --- | --- | --- | --- |
| TNFA_SIGNALING_VIA_NFKB | 3.583E-26 | 2.837 | 182 |
| EPITHELIAL_MESENCHYMAL_TRANSITION | 1.227E-24 | 2.804 | 179 |
| INFLAMMATORY_RESPONSE | 9.568E-18 | 2.581 | 164 |
| E2F_TARGETS | 7.567E-17 | -2.660 | 181 |
| MYOGENESIS | 1.471E-14 | 2.457 | 170 |
| CHOLESTEROL_HOMEOSTASIS | 1.154E-13 | 2.662 | 64 |
| HYPOXIA | 1.077E-10 | 2.251 | 169 |
| IL2_STAT5_SIGNALING | 5.206E-10 | 2.213 | 164 |
| MTORC1_SIGNALING | 5.233E-10 | 2.159 | 178 |
| APICAL_JUNCTION | 1.727E-09 | 2.186 | 158 |
| KRAS_SIGNALING_UP | 5.673E-09 | 2.125 | 162 |
| COMPLEMENT | 4.065E-08 | 2.072 | 151 |
| APOPTOSIS | 7.894E-08 | 2.109 | 138 |
| ANGIOGENESIS | 5.136E-07 | 2.317 | 30 |
| P53_PATHWAY | 6.022E-07 | 1.980 | 175 |
| IL6_JAK_STAT3_SIGNALING | 2.262E-06 | 2.129 | 68 |
| ESTROGEN_RESPONSE_EARLY | 3.812E-06 | 1.896 | 164 |
| ANDROGEN_RESPONSE | 9.147E-06 | 2.022 | 83 |
| TGF_BETA_SIGNALING | 9.730E-06 | 2.104 | 52 |
| GLYCOLYSIS | 1.979E-05 | 1.841 | 165 |
| UV_RESPONSE_DN | 2.857E-05 | 1.860 | 134 |
| ALLOGRAFT_REJECTION | 3.154E-05 | 1.821 | 136 |
| COAGULATION | 3.154E-05 | 1.915 | 89 |
| ESTROGEN_RESPONSE_LATE | 1.684E-04 | 1.733 | 153 |
| DNA_REPAIR | 5.510E-04 | -1.676 | 131 |
| HEME_METABOLISM | 1.098E-03 | -1.564 | 171 |
| NOTCH_SIGNALING | 1.879E-03 | 1.883 | 32 |
| OXIDATIVE_PHOSPHORYLATION | 2.111E-03 | 1.572 | 173 |
| G2M_CHECKPOINT | 2.386E-03 | -1.454 | 186 |
| ADIPOGENESIS | 2.896E-03 | 1.567 | 184 |
| PI3K_AKT_MTOR_SIGNALING | 3.518E-03 | 1.592 | 93 |
| INTERFERON_GAMMA_RESPONSE | 6.473E-03 | 1.514 | 156 |
| APICAL_SURFACE | 9.120E-03 | 1.706 | 33 |
| FATTY_ACID_METABOLISM | 9.679E-03 | 1.501 | 120 |
| UV_RESPONSE_UP | 1.077E-02 | 1.519 | 129 |
| UNFOLDED_PROTEIN_RESPONSE | 1.480E-02 | 1.455 | 105 |

**Table S3. Genes significantly regulated in DMM-pMPC compared with DMM-PBS.** DESeq2, BH, adj p<0.05.

| **gene_name** | **log2FoldChange** | | **pvalue** | | **padj** |
| --- | --- | --- | --- | --- | --- |
| Gpnmb | 5.654 | 9.229E-23 | | 1.302E-18 | |
| Qpct | 2.671 | 2.732E-13 | | 1.836E-09 | |
| Stra6l | 4.908 | 3.903E-13 | | 1.836E-09 | |
| F7 | 4.261 | 8.760E-11 | | 3.090E-07 | |
| Uap1l1 | 0.997 | 3.698E-10 | | 8.697E-07 | |
| Ctss | 2.584 | 3.452E-10 | | 8.697E-07 | |
| Anpep | 2.056 | 4.372E-09 | | 8.814E-06 | |
| Ctsb | 1.172 | 6.130E-09 | | 1.081E-05 | |
| Ctsz | 0.913 | 1.707E-08 | | 2.677E-05 | |
| Cndp2 | 0.966 | 2.413E-08 | | 3.406E-05 | |
| Il7r | 2.190 | 3.919E-08 | | 5.027E-05 | |
| Galnt6 | 1.576 | 4.593E-08 | | 5.401E-05 | |
| Cd68 | 1.636 | 5.362E-08 | | 5.820E-05 | |
| Renbp | 1.128 | 6.207E-08 | | 6.256E-05 | |
| Syngr1 | 2.173 | 7.203E-08 | | 6.776E-05 | |
| Dsel | -0.392 | 8.619E-08 | | 7.601E-05 | |
| Ctsl | 0.769 | 9.424E-08 | | 7.823E-05 | |
| Ptch1 | -0.629 | 1.232E-07 | | 9.660E-05 | |
| Cd200r4 | 2.695 | 1.631E-07 | | 1.211E-04 | |
| F10 | 1.245 | 1.860E-07 | | 1.268E-04 | |
| Grn | 0.775 | 1.886E-07 | | 1.268E-04 | |
| Col9a2 | -0.671 | 2.145E-07 | | 1.376E-04 | |
| Pgap6 | 1.176 | 2.470E-07 | | 1.516E-04 | |
| Hhip | -0.772 | 2.712E-07 | | 1.595E-04 | |
| Npc2 | 0.747 | 3.698E-07 | | 2.087E-04 | |
| Ifi207 | 1.121 | 4.152E-07 | | 2.253E-04 | |
| Slc36a1 | 0.886 | 4.623E-07 | | 2.416E-04 | |
| Cdk20 | 0.680 | 6.071E-07 | | 3.059E-04 | |
| Ptges | -0.587 | 7.456E-07 | | 3.628E-04 | |
| Trem2 | 1.944 | 9.667E-07 | | 4.458E-04 | |
| Myoc | -0.846 | 9.794E-07 | | 4.458E-04 | |
| Scpep1 | 0.540 | 1.385E-06 | | 5.428E-04 | |
| Tcirg1 | 0.709 | 1.379E-06 | | 5.428E-04 | |
| Cstb | 0.830 | 1.252E-06 | | 5.428E-04 | |
| Aldh9a1 | 0.653 | 1.333E-06 | | 5.428E-04 | |
| Otulinl | 1.411 | 1.360E-06 | | 5.428E-04 | |
| Rftn1 | 1.094 | 1.470E-06 | | 5.606E-04 | |
| Psap | 0.996 | 1.565E-06 | | 5.813E-04 | |
| Il3ra | 0.873 | 1.740E-06 | | 6.295E-04 | |
| Msi2 | -0.430 | 1.845E-06 | | 6.508E-04 | |
| Adam8 | 0.595 | 1.899E-06 | | 6.535E-04 | |
| Cd84 | 1.096 | 2.050E-06 | | 6.889E-04 | |
| Tpp1 | 0.473 | 2.131E-06 | | 6.995E-04 | |
| Mpeg1 | 2.020 | 2.195E-06 | | 7.039E-04 | |
| Rnf128 | 2.051 | 2.591E-06 | | 8.125E-04 | |
| Gjc3 | -0.530 | 2.652E-06 | | 8.136E-04 | |
| Pdk1 | -0.605 | 2.870E-06 | | 8.616E-04 | |
| Lat2 | 1.167 | 3.012E-06 | | 8.855E-04 | |
| Tmem106a | 1.020 | 3.088E-06 | | 8.892E-04 | |
| Tmem204 | -0.442 | 3.950E-06 | | 1.115E-03 | |
| Sh2b2 | 0.852 | 5.014E-06 | | 1.387E-03 | |
| Cxadr | -0.729 | 5.231E-06 | | 1.420E-03 | |
| Edil3 | -0.447 | 5.533E-06 | | 1.473E-03 | |
| C77080 | 1.206 | 5.893E-06 | | 1.540E-03 | |
| Fblim1 | 1.220 | 8.170E-06 | | 2.023E-03 | |
| Atp6v1c1 | 0.638 | 8.082E-06 | | 2.023E-03 | |
| Slamf7 | 1.898 | 7.977E-06 | | 2.023E-03 | |
| Bpnt2 | -0.278 | 8.497E-06 | | 2.067E-03 | |
| Gns | 0.542 | 9.307E-06 | | 2.153E-03 | |
| Rabgap1 | -0.299 | 9.089E-06 | | 2.153E-03 | |
| Usp53 | -0.600 | 9.261E-06 | | 2.153E-03 | |
| Fbxl20 | -0.359 | 1.016E-05 | | 2.205E-03 | |
| Ms4a6d | 1.251 | 1.001E-05 | | 2.205E-03 | |
| Col9a3 | -0.635 | 9.773E-06 | | 2.205E-03 | |
| Usp18 | 1.251 | 1.006E-05 | | 2.205E-03 | |
| Cnmd | -0.538 | 1.092E-05 | | 2.300E-03 | |
| B2m | 0.633 | 1.092E-05 | | 2.300E-03 | |
| Mmp19 | 2.177 | 1.136E-05 | | 2.340E-03 | |
| Plin2 | 1.487 | 1.144E-05 | | 2.340E-03 | |
| P2ry6 | 1.017 | 1.176E-05 | | 2.370E-03 | |
| Mmp12 | 1.773 | 1.215E-05 | | 2.414E-03 | |
| Gla | 0.974 | 1.260E-05 | | 2.447E-03 | |
| Chadl | -0.549 | 1.266E-05 | | 2.447E-03 | |
| Irf9 | 0.457 | 1.306E-05 | | 2.490E-03 | |
| Gli2 | -0.599 | 1.436E-05 | | 2.702E-03 | |
| Gpr137b | 0.846 | 1.528E-05 | | 2.800E-03 | |
| Edem2 | 0.444 | 1.525E-05 | | 2.800E-03 | |
| Fnip2 | 0.448 | 1.566E-05 | | 2.833E-03 | |
| Lgals3 | 0.699 | 1.597E-05 | | 2.853E-03 | |
| Ap1b1 | 0.274 | 1.658E-05 | | 2.909E-03 | |
| Sdf2l1 | 0.468 | 1.690E-05 | | 2.909E-03 | |
| Itm2a | -0.657 | 1.681E-05 | | 2.909E-03 | |
| Ccl6 | 1.037 | 1.773E-05 | | 2.956E-03 | |
| Tbc1d9 | 1.125 | 1.781E-05 | | 2.956E-03 | |
| Mfsd12 | 0.784 | 1.772E-05 | | 2.956E-03 | |
| Slc11a1 | 0.690 | 1.841E-05 | | 3.021E-03 | |
| Lgals8 | 0.342 | 1.909E-05 | | 3.096E-03 | |
| Rassf2 | 0.830 | 2.033E-05 | | 3.229E-03 | |
| Dtx4 | 0.639 | 2.036E-05 | | 3.229E-03 | |
| Il1b | -0.601 | 2.095E-05 | | 3.284E-03 | |
| Slfn5 | 0.865 | 2.175E-05 | | 3.373E-03 | |
| Fcgr3 | 0.754 | 2.199E-05 | | 3.373E-03 | |
| Pik3r5 | 0.784 | 2.267E-05 | | 3.403E-03 | |
| Lgr4 | -0.364 | 2.255E-05 | | 3.403E-03 | |
| Vps13b | -0.356 | 2.356E-05 | | 3.499E-03 | |
| Itgb7 | 1.008 | 2.417E-05 | | 3.553E-03 | |
| P2rx4 | 0.470 | 2.471E-05 | | 3.558E-03 | |
| Sspn | -0.448 | 2.458E-05 | | 3.558E-03 | |
| Mbp | -0.478 | 2.506E-05 | | 3.572E-03 | |
| Ppic | -0.355 | 2.653E-05 | | 3.671E-03 | |
| Thoc6 | 0.553 | 2.650E-05 | | 3.671E-03 | |
| Nckap5 | -0.633 | 2.619E-05 | | 3.671E-03 | |
| Gusb | 0.945 | 2.727E-05 | | 3.688E-03 | |
| Casp1 | 0.930 | 2.744E-05 | | 3.688E-03 | |
| Ppp1r36 | -1.283 | 2.715E-05 | | 3.688E-03 | |
| Ephb4 | -0.373 | 2.841E-05 | | 3.782E-03 | |
| Vat1 | 0.611 | 2.882E-05 | | 3.801E-03 | |
| Rnh1 | 0.490 | 3.024E-05 | | 3.951E-03 | |
| Lbh | -0.462 | 3.141E-05 | | 4.045E-03 | |
| Wwtr1 | -0.221 | 3.153E-05 | | 4.045E-03 | |
| Brwd3 | -0.411 | 3.204E-05 | | 4.073E-03 | |
| Pamr1 | 1.175 | 3.249E-05 | | 4.094E-03 | |
| B3gnt9 | -0.424 | 3.461E-05 | | 4.322E-03 | |
| Mtss2 | -0.338 | 3.588E-05 | | 4.364E-03 | |
| H2-T23 | 0.758 | 3.572E-05 | | 4.364E-03 | |
| Slc8a3 | -0.471 | 3.570E-05 | | 4.364E-03 | |
| Tank | 0.300 | 3.619E-05 | | 4.365E-03 | |
| Apobec1 | 1.025 | 3.738E-05 | | 4.470E-03 | |
| Frrs1 | 0.888 | 3.837E-05 | | 4.550E-03 | |
| Lyve1 | -0.810 | 4.132E-05 | | 4.859E-03 | |
| Ctsd | 1.088 | 4.227E-05 | | 4.905E-03 | |
| Katnal1 | -0.451 | 4.241E-05 | | 4.905E-03 | |
| Smo | -0.509 | 4.845E-05 | | 5.513E-03 | |
| Anxa3 | 0.294 | 4.832E-05 | | 5.513E-03 | |
| Alpl | -0.471 | 5.131E-05 | | 5.793E-03 | |
| Sparc | -0.541 | 5.207E-05 | | 5.831E-03 | |
| Tmem132a | 0.918 | 5.400E-05 | | 5.953E-03 | |
| Dpp7 | 0.770 | 5.399E-05 | | 5.953E-03 | |
| Zbp1 | 1.218 | 6.124E-05 | | 6.699E-03 | |
| Tapbp | 0.227 | 6.173E-05 | | 6.700E-03 | |
| Cyba | 1.010 | 6.392E-05 | | 6.731E-03 | |
| Cd180 | 1.490 | 6.307E-05 | | 6.731E-03 | |
| Sec11c | 0.432 | 6.351E-05 | | 6.731E-03 | |
| Nrg1 | 1.504 | 6.341E-05 | | 6.731E-03 | |
| Hilpda | 0.636 | 6.500E-05 | | 6.794E-03 | |
| Nxpe5 | 1.741 | 6.559E-05 | | 6.805E-03 | |
| Mecp2 | -0.288 | 6.852E-05 | | 7.057E-03 | |
| Havcr2 | 0.844 | 6.947E-05 | | 7.104E-03 | |
| Rfx5 | -0.609 | 7.101E-05 | | 7.201E-03 | |
| Wipi1 | -0.315 | 7.177E-05 | | 7.201E-03 | |
| H2-K1 | 0.495 | 7.196E-05 | | 7.201E-03 | |
| P3h3 | -0.407 | 7.403E-05 | | 7.356E-03 | |
| C1qtnf6 | -0.486 | 7.556E-05 | | 7.456E-03 | |
| Tmem104 | 0.532 | 7.672E-05 | | 7.518E-03 | |
| Tlr8 | 1.013 | 7.817E-05 | | 7.607E-03 | |
| Lhfpl2 | 1.233 | 7.899E-05 | | 7.634E-03 | |
| Tmsb10 | 0.656 | 8.398E-05 | | 8.061E-03 | |
| Vsig4 | -1.010 | 8.592E-05 | | 8.192E-03 | |
| Gtf2f1 | 0.246 | 8.837E-05 | | 8.258E-03 | |
| Clec3a | -0.583 | 8.769E-05 | | 8.258E-03 | |
| Mdfic | 0.366 | 8.814E-05 | | 8.258E-03 | |
| Hpcal1 | 0.503 | 9.017E-05 | | 8.371E-03 | |
| Slc27a1 | 0.788 | 9.147E-05 | | 8.436E-03 | |
| Clec4d | 0.573 | 9.853E-05 | | 9.029E-03 | |
| Mfge8 | -0.504 | 1.011E-04 | | 9.204E-03 | |
| Cd200r1 | 0.963 | 1.026E-04 | | 9.222E-03 | |
| Ulk1 | -0.447 | 1.026E-04 | | 9.222E-03 | |
| Setd7 | -0.307 | 1.033E-04 | | 9.224E-03 | |
| H2-D1 | 0.429 | 1.076E-04 | | 9.550E-03 | |
| Ap2s1 | 0.422 | 1.105E-04 | | 9.650E-03 | |
| Slc37a2 | 0.786 | 1.101E-04 | | 9.650E-03 | |
| Tgfbi | 0.670 | 1.108E-04 | | 9.650E-03 | |
| Mfsd5 | 0.310 | 1.134E-04 | | 9.819E-03 | |
| Soat1 | 0.453 | 1.142E-04 | | 9.827E-03 | |
| Pianp | 1.740 | 1.211E-04 | | 1.026E-02 | |
| Dixdc1 | -0.541 | 1.214E-04 | | 1.026E-02 | |
| Trabd2b | -0.427 | 1.214E-04 | | 1.026E-02 | |
| Slc44a2 | -0.356 | 1.227E-04 | | 1.031E-02 | |
| Dgki | -0.817 | 1.249E-04 | | 1.040E-02 | |
| Sim2 | -0.421 | 1.253E-04 | | 1.040E-02 | |
| Gpx7 | -0.332 | 1.272E-04 | | 1.043E-02 | |
| Csf2rb2 | 0.662 | 1.271E-04 | | 1.043E-02 | |
| Sesn3 | -0.520 | 1.281E-04 | | 1.045E-02 | |
| Gripap1 | 0.285 | 1.315E-04 | | 1.066E-02 | |
| Pdxk | 0.536 | 1.365E-04 | | 1.100E-02 | |
| Kcna6 | -0.452 | 1.389E-04 | | 1.114E-02 | |
| Esyt1 | 0.450 | 1.432E-04 | | 1.135E-02 | |
| Neo1 | -0.346 | 1.428E-04 | | 1.135E-02 | |
| Spon1 | -0.463 | 1.467E-04 | | 1.157E-02 | |
| Scube1 | -0.424 | 1.484E-04 | | 1.163E-02 | |
| Fam89a | -0.480 | 1.514E-04 | | 1.181E-02 | |
| Col11a1 | -0.472 | 1.559E-04 | | 1.208E-02 | |
| Nid2 | -0.423 | 1.568E-04 | | 1.209E-02 | |
| Hoxc8 | -0.495 | 1.598E-04 | | 1.225E-02 | |
| Mtus1 | -0.321 | 1.648E-04 | | 1.257E-02 | |
| Colgalt2 | -0.482 | 1.667E-04 | | 1.264E-02 | |
| Ace | -0.426 | 1.701E-04 | | 1.270E-02 | |
| F5 | -0.390 | 1.689E-04 | | 1.270E-02 | |
| Igdcc4 | -0.559 | 1.692E-04 | | 1.270E-02 | |
| Mroh1 | 0.334 | 1.714E-04 | | 1.271E-02 | |
| Sphk1 | 0.483 | 1.721E-04 | | 1.271E-02 | |
| Ccdc80 | -0.369 | 1.740E-04 | | 1.277E-02 | |
| Bcar1 | -0.425 | 1.752E-04 | | 1.277E-02 | |
| Myo6 | -0.407 | 1.756E-04 | | 1.277E-02 | |
| Cd93 | 1.016 | 1.766E-04 | | 1.278E-02 | |
| Tspan2 | -0.359 | 1.793E-04 | | 1.291E-02 | |
| Dact3 | -0.567 | 1.815E-04 | | 1.300E-02 | |
| Ctsa | 0.423 | 1.842E-04 | | 1.308E-02 | |
| Tshz2 | -0.465 | 1.845E-04 | | 1.308E-02 | |
| Trpv4 | -0.336 | 1.881E-04 | | 1.327E-02 | |
| Fcgr1 | 1.366 | 1.912E-04 | | 1.342E-02 | |
| Prkx | 0.325 | 1.931E-04 | | 1.349E-02 | |
| Nfasc | -0.336 | 1.974E-04 | | 1.372E-02 | |
| Bcl2a1b | 1.391 | 1.985E-04 | | 1.373E-02 | |
| Dctn5 | 0.343 | 2.038E-04 | | 1.389E-02 | |
| Arhgap29 | -0.358 | 2.030E-04 | | 1.389E-02 | |
| Synpo | -0.354 | 2.027E-04 | | 1.389E-02 | |
| Plgrkt | 0.551 | 2.087E-04 | | 1.402E-02 | |
| Sfrp5 | -0.650 | 2.086E-04 | | 1.402E-02 | |
| Chd6 | -0.319 | 2.081E-04 | | 1.402E-02 | |
| Scrg1 | -0.446 | 2.113E-04 | | 1.413E-02 | |
| Hspa8 | 0.336 | 2.123E-04 | | 1.413E-02 | |
| C3ar1 | 1.121 | 2.135E-04 | | 1.414E-02 | |
| Cx3cl1 | -0.471 | 2.174E-04 | | 1.432E-02 | |
| Cd300c2 | 0.979 | 2.182E-04 | | 1.432E-02 | |
| Relb | -0.325 | 2.273E-04 | | 1.462E-02 | |
| B4galt5 | 0.494 | 2.279E-04 | | 1.462E-02 | |
| Atl3 | -0.268 | 2.260E-04 | | 1.462E-02 | |
| Stk32b | -0.504 | 2.261E-04 | | 1.462E-02 | |
| Tnfrsf26 | 0.775 | 2.259E-04 | | 1.462E-02 | |
| Bahcc1 | -0.459 | 2.308E-04 | | 1.474E-02 | |
| Etv5 | -0.401 | 2.336E-04 | | 1.474E-02 | |
| Zfp36l1 | -0.333 | 2.324E-04 | | 1.474E-02 | |
| Parp14 | 0.768 | 2.339E-04 | | 1.474E-02 | |
| Omd | -0.484 | 2.375E-04 | | 1.489E-02 | |
| Fgfrl1 | -0.343 | 2.394E-04 | | 1.495E-02 | |
| Edem1 | 0.290 | 2.460E-04 | | 1.521E-02 | |
| Tprg | -0.988 | 2.480E-04 | | 1.521E-02 | |
| Adamts18 | -0.588 | 2.462E-04 | | 1.521E-02 | |
| Hnrnpm | 0.177 | 2.471E-04 | | 1.521E-02 | |
| Dnase2a | 0.485 | 2.512E-04 | | 1.529E-02 | |
| Src | -0.280 | 2.514E-04 | | 1.529E-02 | |
| Pld3 | 0.867 | 2.621E-04 | | 1.586E-02 | |
| Lbhd2 | -0.920 | 2.630E-04 | | 1.586E-02 | |
| Hgf | 1.232 | 2.687E-04 | | 1.614E-02 | |
| Cdk11b | 0.249 | 2.706E-04 | | 1.614E-02 | |
| Asah1 | 0.324 | 2.711E-04 | | 1.614E-02 | |
| Jak2 | -0.235 | 2.731E-04 | | 1.615E-02 | |
| Scly | 0.777 | 2.736E-04 | | 1.615E-02 | |
| Zhx3 | -0.283 | 2.774E-04 | | 1.631E-02 | |
| Ms4a6b | 0.917 | 2.797E-04 | | 1.633E-02 | |
| Ecm2 | -0.387 | 2.801E-04 | | 1.633E-02 | |
| Twsg1 | -0.371 | 2.817E-04 | | 1.636E-02 | |
| Krt17 | 0.635 | 2.881E-04 | | 1.666E-02 | |
| Kif1a | 1.113 | 2.962E-04 | | 1.706E-02 | |
| Coro1b | 0.293 | 3.005E-04 | | 1.724E-02 | |
| Efnb2 | -0.537 | 3.095E-04 | | 1.768E-02 | |
| Mturn | -0.480 | 3.193E-04 | | 1.817E-02 | |
| Jmy | -0.334 | 3.217E-04 | | 1.823E-02 | |
| Arpin | -0.374 | 3.252E-04 | | 1.835E-02 | |
| Dtx3l | 0.489 | 3.285E-04 | | 1.844E-02 | |
| Ncr1 | 3.046 | 3.292E-04 | | 1.844E-02 | |
| Myh10 | -0.284 | 3.412E-04 | | 1.888E-02 | |
| Slc15a3 | 0.689 | 3.404E-04 | | 1.888E-02 | |
| Agbl3 | -0.713 | 3.407E-04 | | 1.888E-02 | |
| Cemip | -0.544 | 3.461E-04 | | 1.908E-02 | |
| Lyz2 | 1.275 | 3.505E-04 | | 1.924E-02 | |
| Slc29a3 | 0.596 | 3.573E-04 | | 1.943E-02 | |
| Rab1a | 0.157 | 3.595E-04 | | 1.943E-02 | |
| Hpgds | 1.127 | 3.562E-04 | | 1.943E-02 | |
| Peds1 | 0.346 | 3.588E-04 | | 1.943E-02 | |
| Scarf2 | -0.369 | 3.640E-04 | | 1.961E-02 | |
| Rps19bp1 | 0.350 | 3.775E-04 | | 2.026E-02 | |
| Nr1d2 | -0.283 | 3.818E-04 | | 2.041E-02 | |
| Cln8 | 0.335 | 3.840E-04 | | 2.045E-02 | |
| Creg1 | 0.539 | 3.888E-04 | | 2.063E-02 | |
| Larp6 | -0.403 | 3.919E-04 | | 2.071E-02 | |
| Pycard | 0.998 | 3.991E-04 | | 2.102E-02 | |
| Celsr2 | -0.543 | 4.025E-04 | | 2.111E-02 | |
| Fap | -0.348 | 4.072E-04 | | 2.128E-02 | |
| Susd5 | -0.448 | 4.308E-04 | | 2.243E-02 | |
| Igsf10 | -0.516 | 4.328E-04 | | 2.245E-02 | |
| Gltp | 0.417 | 4.353E-04 | | 2.250E-02 | |
| Vdr | 0.492 | 4.396E-04 | | 2.264E-02 | |
| Slc35f1 | -1.795 | 4.463E-04 | | 2.290E-02 | |
| Erlec1 | -0.305 | 4.557E-04 | | 2.321E-02 | |
| Chst1 | -0.406 | 4.550E-04 | | 2.321E-02 | |
| Trnp1 | 1.267 | 4.594E-04 | | 2.323E-02 | |
| Kcnj15 | -0.474 | 4.580E-04 | | 2.323E-02 | |
| Trim25 | 0.420 | 4.661E-04 | | 2.349E-02 | |
| Nckap1l | 0.521 | 4.699E-04 | | 2.360E-02 | |
| Dipk2a | -0.389 | 4.769E-04 | | 2.386E-02 | |
| Esd | 0.446 | 4.787E-04 | | 2.387E-02 | |
| Lgmn | 0.971 | 4.909E-04 | | 2.424E-02 | |
| Klf7 | -0.323 | 4.905E-04 | | 2.424E-02 | |
| Arl11 | 1.134 | 4.912E-04 | | 2.424E-02 | |
| Hspa4 | 0.176 | 4.980E-04 | | 2.449E-02 | |
| Slc38a3 | -0.433 | 5.161E-04 | | 2.458E-02 | |
| Zfp607a | -0.697 | 5.178E-04 | | 2.458E-02 | |
| Jpt1 | 0.465 | 5.282E-04 | | 2.458E-02 | |
| Lrp12 | 0.511 | 5.183E-04 | | 2.458E-02 | |
| Tef | -0.358 | 5.295E-04 | | 2.458E-02 | |
| Umps | 0.302 | 5.053E-04 | | 2.458E-02 | |
| Xdh | 0.398 | 5.192E-04 | | 2.458E-02 | |
| Gde1 | 0.320 | 5.077E-04 | | 2.458E-02 | |
| Akap9 | -0.348 | 5.293E-04 | | 2.458E-02 | |
| Pcdhb12 | -1.668 | 5.140E-04 | | 2.458E-02 | |
| Gp5 | 1.789 | 5.053E-04 | | 2.458E-02 | |
| Amz1 | 1.036 | 5.169E-04 | | 2.458E-02 | |
| Ftl1 | 0.582 | 5.087E-04 | | 2.458E-02 | |
| Sox6 | -0.343 | 5.281E-04 | | 2.458E-02 | |
| Slc8a1 | 1.198 | 5.295E-04 | | 2.458E-02 | |
| Fry | -0.376 | 5.260E-04 | | 2.458E-02 | |
| Naip2 | 0.590 | 5.181E-04 | | 2.458E-02 | |
| Plekho1 | 0.715 | 5.500E-04 | | 2.503E-02 | |
| Frzb | -0.433 | 5.435E-04 | | 2.503E-02 | |
| Nceh1 | 0.961 | 5.498E-04 | | 2.503E-02 | |
| Lgr6 | -0.468 | 5.496E-04 | | 2.503E-02 | |
| Fxyd3 | -0.376 | 5.469E-04 | | 2.503E-02 | |
| Tm4sf19 | 0.967 | 5.500E-04 | | 2.503E-02 | |
| Treml1 | 1.606 | 5.573E-04 | | 2.525E-02 | |
| D630045J12Rik | -0.433 | 5.583E-04 | | 2.525E-02 | |
| C1qtnf1 | -0.404 | 5.620E-04 | | 2.534E-02 | |
| Tnrc6b | -0.393 | 5.743E-04 | | 2.581E-02 | |
| Adamtsl1 | -0.875 | 5.869E-04 | | 2.629E-02 | |
| Itgam | 0.645 | 5.977E-04 | | 2.667E-02 | |
| Msrb3 | -0.297 | 5.990E-04 | | 2.667E-02 | |
| Trappc1 | 0.468 | 6.038E-04 | | 2.679E-02 | |
| Dennd2c | -0.353 | 6.162E-04 | | 2.704E-02 | |
| Pim1 | 0.257 | 6.159E-04 | | 2.704E-02 | |
| Rab11fip2 | -0.426 | 6.170E-04 | | 2.704E-02 | |
| Milr1 | 0.950 | 6.126E-04 | | 2.704E-02 | |
| Entpd7 | 0.354 | 6.209E-04 | | 2.713E-02 | |
| Prkd1 | -0.374 | 6.250E-04 | | 2.722E-02 | |
| Cers6 | 0.485 | 6.301E-04 | | 2.727E-02 | |
| Hspe1 | 0.267 | 6.285E-04 | | 2.727E-02 | |
| Gtf2i | -0.239 | 6.363E-04 | | 2.746E-02 | |
| Ctsf | -0.374 | 6.420E-04 | | 2.762E-02 | |
| Elovl5 | 0.270 | 6.476E-04 | | 2.778E-02 | |
| Gba | 0.270 | 6.555E-04 | | 2.799E-02 | |
| Phc3 | -0.236 | 6.565E-04 | | 2.799E-02 | |
| Pdzrn3 | -0.287 | 6.617E-04 | | 2.809E-02 | |
| Gpc6 | -0.453 | 6.629E-04 | | 2.809E-02 | |
| Abcc1 | -0.332 | 6.703E-04 | | 2.832E-02 | |
| Glmp | 0.357 | 6.838E-04 | | 2.869E-02 | |
| F2rl2 | 1.244 | 6.840E-04 | | 2.869E-02 | |
| Abcf1 | 0.185 | 6.851E-04 | | 2.869E-02 | |
| Cilp2 | -0.480 | 6.888E-04 | | 2.876E-02 | |
| Spata13 | -0.300 | 6.997E-04 | | 2.895E-02 | |
| Stk26 | -0.314 | 6.993E-04 | | 2.895E-02 | |
| Daam2 | -0.320 | 6.962E-04 | | 2.895E-02 | |
| Lpar4 | -0.448 | 7.110E-04 | | 2.934E-02 | |
| Egln3 | -0.591 | 7.194E-04 | | 2.943E-02 | |
| Gchfr | 2.250 | 7.154E-04 | | 2.943E-02 | |
| Tmem26 | 1.267 | 7.193E-04 | | 2.943E-02 | |
| Rrm2b | -0.357 | 7.403E-04 | | 3.019E-02 | |
| Ptpn14 | -0.337 | 7.489E-04 | | 3.028E-02 | |
| Fbln7 | -0.297 | 7.485E-04 | | 3.028E-02 | |
| Snx1 | 0.236 | 7.473E-04 | | 3.028E-02 | |
| Clec10a | 1.166 | 7.511E-04 | | 3.028E-02 | |
| Baz2b | -0.265 | 7.595E-04 | | 3.053E-02 | |
| Shisa2 | -0.470 | 7.679E-04 | | 3.078E-02 | |
| Tcn2 | 0.513 | 7.713E-04 | | 3.083E-02 | |
| Vim | 0.659 | 7.887E-04 | | 3.144E-02 | |
| Gprc5c | -0.360 | 7.971E-04 | | 3.168E-02 | |
| Atp6v1b2 | 0.510 | 8.126E-04 | | 3.221E-02 | |
| Zfp704 | -0.365 | 8.152E-04 | | 3.222E-02 | |
| Ppp3cc | -0.389 | 8.212E-04 | | 3.231E-02 | |
| Cd2 | 1.581 | 8.221E-04 | | 3.231E-02 | |
| Nus1 | 0.211 | 8.365E-04 | | 3.279E-02 | |
| Pnp | 0.218 | 8.427E-04 | | 3.294E-02 | |
| Mlkl | 0.928 | 8.462E-04 | | 3.298E-02 | |
| Ttc28 | -0.477 | 8.551E-04 | | 3.324E-02 | |
| Pcsk6 | -0.358 | 8.631E-04 | | 3.346E-02 | |
| Exoc1 | 0.325 | 8.658E-04 | | 3.347E-02 | |
| Ppm1h | 0.469 | 8.747E-04 | | 3.364E-02 | |
| Fzd7 | -0.330 | 8.750E-04 | | 3.364E-02 | |
| Mfsd1 | 0.550 | 8.775E-04 | | 3.365E-02 | |
| Por | 0.493 | 8.870E-04 | | 3.374E-02 | |
| Spcs2 | 0.274 | 8.867E-04 | | 3.374E-02 | |
| Tmem199 | 0.388 | 8.860E-04 | | 3.374E-02 | |
| Tmed5 | 0.279 | 8.907E-04 | | 3.379E-02 | |
| Smarca1 | -0.375 | 8.965E-04 | | 3.382E-02 | |
| Il1rl2 | 0.740 | 8.959E-04 | | 3.382E-02 | |
| Sorbs1 | -0.382 | 9.121E-04 | | 3.423E-02 | |
| Mpz | -4.144 | 9.121E-04 | | 3.423E-02 | |
| Dab2ip | -0.244 | 9.162E-04 | | 3.429E-02 | |
| Nedd4 | -0.207 | 9.212E-04 | | 3.430E-02 | |
| Gbp7 | 0.507 | 9.207E-04 | | 3.430E-02 | |
| Cnksr3 | -0.395 | 9.372E-04 | | 3.479E-02 | |
| Mpp1 | 0.445 | 9.394E-04 | | 3.479E-02 | |
| Snorc | -0.344 | 9.439E-04 | | 3.487E-02 | |
| Ms4a4a | 0.892 | 9.520E-04 | | 3.507E-02 | |
| Fam162a | -0.456 | 9.818E-04 | | 3.549E-02 | |
| Hal | 1.243 | 9.835E-04 | | 3.549E-02 | |
| Npr3 | -0.391 | 9.823E-04 | | 3.549E-02 | |
| Car13 | 0.616 | 9.727E-04 | | 3.549E-02 | |
| Prkcz | -0.573 | 9.841E-04 | | 3.549E-02 | |
| Atp13a2 | 0.621 | 9.859E-04 | | 3.549E-02 | |
| Gnaz | 1.259 | 9.737E-04 | | 3.549E-02 | |
| Adora1 | -0.589 | 9.739E-04 | | 3.549E-02 | |
| Lclat1 | -0.304 | 9.696E-04 | | 3.549E-02 | |
| Lgals9 | 1.017 | 9.902E-04 | | 3.555E-02 | |
| Bax | 0.301 | 1.011E-03 | | 3.619E-02 | |
| Hsph1 | 0.317 | 1.016E-03 | | 3.628E-02 | |
| Col24a1 | -0.545 | 1.027E-03 | | 3.649E-02 | |
| Slc35f6 | 0.395 | 1.024E-03 | | 3.649E-02 | |
| Lamtor3 | 0.270 | 1.029E-03 | | 3.649E-02 | |
| Tbxas1 | 0.598 | 1.042E-03 | | 3.666E-02 | |
| Dgkz | 0.258 | 1.042E-03 | | 3.666E-02 | |
| Irak4 | 0.329 | 1.040E-03 | | 3.666E-02 | |
| Golm2 | -0.316 | 1.044E-03 | | 3.666E-02 | |
| Vps26a | 0.287 | 1.054E-03 | | 3.684E-02 | |
| Itga2b | 0.780 | 1.055E-03 | | 3.684E-02 | |
| Ak4 | -0.431 | 1.065E-03 | | 3.710E-02 | |
| Armh4 | -0.499 | 1.067E-03 | | 3.710E-02 | |
| Neurl1b | -0.431 | 1.074E-03 | | 3.722E-02 | |
| Lgals3bp | 0.789 | 1.079E-03 | | 3.730E-02 | |
| Rhov | 1.332 | 1.082E-03 | | 3.732E-02 | |
| Epsti1 | 0.965 | 1.084E-03 | | 3.732E-02 | |
| Psmb8 | 0.927 | 1.107E-03 | | 3.801E-02 | |
| 0610040J01Rik | 0.890 | 1.114E-03 | | 3.814E-02 | |
| Coro2a | 0.929 | 1.123E-03 | | 3.836E-02 | |
| Capg | 0.385 | 1.129E-03 | | 3.847E-02 | |
| Dhx58 | 0.713 | 1.139E-03 | | 3.851E-02 | |
| Naaa | 0.617 | 1.141E-03 | | 3.851E-02 | |
| Pth1r | -0.389 | 1.136E-03 | | 3.851E-02 | |
| Gdf15 | 1.007 | 1.138E-03 | | 3.851E-02 | |
| Cebpa | 0.950 | 1.145E-03 | | 3.856E-02 | |
| Nfix | -0.296 | 1.164E-03 | | 3.912E-02 | |
| Col10a1 | -0.366 | 1.185E-03 | | 3.972E-02 | |
| Psmd14 | 0.315 | 1.189E-03 | | 3.975E-02 | |
| Aamp | 0.172 | 1.195E-03 | | 3.985E-02 | |
| Vps29 | 0.304 | 1.200E-03 | | 3.992E-02 | |
| Smoc2 | -0.393 | 1.218E-03 | | 4.045E-02 | |
| Parp9 | 0.372 | 1.231E-03 | | 4.077E-02 | |
| Rbx1 | 0.238 | 1.241E-03 | | 4.101E-02 | |
| Crybg3 | -0.366 | 1.246E-03 | | 4.107E-02 | |
| Gli1 | -0.569 | 1.252E-03 | | 4.107E-02 | |
| Arhgef17 | -0.347 | 1.254E-03 | | 4.107E-02 | |
| Gnpda1 | 0.580 | 1.254E-03 | | 4.107E-02 | |
| Rtp4 | 0.786 | 1.266E-03 | | 4.134E-02 | |
| Wee1 | 0.581 | 1.292E-03 | | 4.211E-02 | |
| Ttyh1 | 1.319 | 1.315E-03 | | 4.276E-02 | |
| Atp6v0c | 0.367 | 1.334E-03 | | 4.298E-02 | |
| Ctsh | 0.402 | 1.332E-03 | | 4.298E-02 | |
| Creg2 | 3.636 | 1.326E-03 | | 4.298E-02 | |
| Myl3 | -2.547 | 1.332E-03 | | 4.298E-02 | |
| Zbtb4 | -0.341 | 1.344E-03 | | 4.312E-02 | |
| Ldlrad4 | -0.337 | 1.344E-03 | | 4.312E-02 | |
| Adamtsl5 | 0.811 | 1.350E-03 | | 4.321E-02 | |
| Pdgfrl | -0.367 | 1.357E-03 | | 4.323E-02 | |
| Ppp1r3g | -1.146 | 1.356E-03 | | 4.323E-02 | |
| Man2b1 | 0.307 | 1.377E-03 | | 4.336E-02 | |
| Rprd1b | -0.195 | 1.367E-03 | | 4.336E-02 | |
| Ctdspl | -0.358 | 1.370E-03 | | 4.336E-02 | |
| Wscd2 | -0.403 | 1.374E-03 | | 4.336E-02 | |
| Gpr27 | -0.557 | 1.373E-03 | | 4.336E-02 | |
| Chst3 | -0.341 | 1.383E-03 | | 4.348E-02 | |
| Gna12 | -0.222 | 1.396E-03 | | 4.378E-02 | |
| Fbln5 | 0.458 | 1.406E-03 | | 4.379E-02 | |
| Actr1a | 0.154 | 1.401E-03 | | 4.379E-02 | |
| Klf2 | -0.419 | 1.406E-03 | | 4.379E-02 | |
| Hbp1 | -0.224 | 1.426E-03 | | 4.406E-02 | |
| Lrrc27 | 1.076 | 1.442E-03 | | 4.406E-02 | |
| Abcd3 | -0.258 | 1.446E-03 | | 4.406E-02 | |
| Klhdc10 | -0.169 | 1.427E-03 | | 4.406E-02 | |
| Rap2b | 0.496 | 1.427E-03 | | 4.406E-02 | |
| Tspan14 | 0.569 | 1.419E-03 | | 4.406E-02 | |
| Hepacam2 | 2.724 | 1.435E-03 | | 4.406E-02 | |
| Klhl5 | -0.293 | 1.443E-03 | | 4.406E-02 | |
| Anks1b | -0.607 | 1.435E-03 | | 4.406E-02 | |
| Ifi47 | 1.055 | 1.440E-03 | | 4.406E-02 | |
| Spon2 | -0.787 | 1.452E-03 | | 4.415E-02 | |
| Upk1a | 2.057 | 1.475E-03 | | 4.427E-02 | |
| Csad | -0.333 | 1.469E-03 | | 4.427E-02 | |
| B3gnt8 | 1.002 | 1.459E-03 | | 4.427E-02 | |
| Dhrs3 | 0.618 | 1.474E-03 | | 4.427E-02 | |
| Lgals1 | 0.909 | 1.469E-03 | | 4.427E-02 | |
| Nlrc5 | 0.681 | 1.468E-03 | | 4.427E-02 | |
| Loxl3 | -0.312 | 1.509E-03 | | 4.494E-02 | |
| Adgre1 | 1.101 | 1.503E-03 | | 4.494E-02 | |
| Carmil1 | -0.267 | 1.513E-03 | | 4.494E-02 | |
| Col15a1 | -0.288 | 1.510E-03 | | 4.494E-02 | |
| Nynrin | -0.395 | 1.510E-03 | | 4.494E-02 | |
| Col2a1 | -0.547 | 1.537E-03 | | 4.546E-02 | |
| Tfec | 0.785 | 1.535E-03 | | 4.546E-02 | |
| Tmem45a | -0.462 | 1.556E-03 | | 4.564E-02 | |
| Mbtps1 | -0.255 | 1.550E-03 | | 4.564E-02 | |
| Egln1 | -0.401 | 1.554E-03 | | 4.564E-02 | |
| Il17d | -0.427 | 1.553E-03 | | 4.564E-02 | |
| Col9a1 | -0.899 | 1.561E-03 | | 4.569E-02 | |
| Vmp1 | 0.239 | 1.564E-03 | | 4.570E-02 | |
| Prkg1 | -0.473 | 1.581E-03 | | 4.609E-02 | |
| Bst2 | 1.049 | 1.588E-03 | | 4.620E-02 | |
| Mrap | 1.474 | 1.601E-03 | | 4.649E-02 | |
| Galnt11 | -0.311 | 1.606E-03 | | 4.653E-02 | |
| Ifih1 | 0.600 | 1.610E-03 | | 4.656E-02 | |
| Utrn | -0.283 | 1.622E-03 | | 4.681E-02 | |
| D8Ertd738e | 0.216 | 1.630E-03 | | 4.694E-02 | |
| Muc1 | -0.384 | 1.638E-03 | | 4.709E-02 | |
| Cyp4v3 | 0.471 | 1.643E-03 | | 4.712E-02 | |
| Bmp8a | -0.338 | 1.659E-03 | | 4.740E-02 | |
| Mboat1 | -0.413 | 1.659E-03 | | 4.740E-02 | |
| 1700017B05Rik | 0.412 | 1.667E-03 | | 4.752E-02 | |
| Tshz1 | -0.315 | 1.673E-03 | | 4.760E-02 | |
| Adgrg2 | -0.307 | 1.680E-03 | | 4.760E-02 | |
| Slamf8 | 2.111 | 1.680E-03 | | 4.760E-02 | |
| Frmd6 | -0.338 | 1.690E-03 | | 4.780E-02 | |
| Qsox1 | -0.217 | 1.695E-03 | | 4.784E-02 | |
| Sgpl1 | 0.431 | 1.710E-03 | | 4.817E-02 | |
| Atp6ap2 | 0.314 | 1.724E-03 | | 4.838E-02 | |
| Card11 | 1.445 | 1.725E-03 | | 4.838E-02 | |
| Mxra8 | -0.313 | 1.730E-03 | | 4.842E-02 | |
| Gcnt2 | 0.262 | 1.737E-03 | | 4.853E-02 | |
| Smpd3 | -0.507 | 1.744E-03 | | 4.854E-02 | |
| Plcb1 | -0.326 | 1.743E-03 | | 4.854E-02 | |
| Plat | 0.430 | 1.766E-03 | | 4.905E-02 | |
| Efhd2 | 0.397 | 1.772E-03 | | 4.912E-02 | |
| P4ha2 | -0.373 | 1.780E-03 | | 4.926E-02 | |
| Calm1 | 0.315 | 1.789E-03 | | 4.940E-02 | |
| Scara3 | -0.514 | 1.792E-03 | | 4.940E-02 | |
| Sh3bgrl3 | 0.691 | 1.810E-03 | | 4.979E-02 | |
| Sdc3 | -0.296 | 1.818E-03 | | 4.990E-02 | |
| Klc3 | -0.429 | 1.825E-03 | | 4.992E-02 | |
| Tnfsf13 | 1.211 | 1.825E-03 | | 4.992E-02 | |

**Table S4. Significant regulated pathways by gene enrichment analysis (Hallmark) of DMM-pMPC vs DMM-PBS. FGSEA analysis, BH adj. p < 0.05.**

| **pathway** | **padj** | | **NES** | | **size** | |
| --- | --- | --- | --- | --- | --- | --- |
| MYC_TARGETS_V1 | | 9.523E-15 | | 2.584 | | 178 |
| INTERFERON_ALPHA_RESPONSE | | 4.549E-12 | | 2.731 | | 73 |
| E2F_TARGETS | | 1.877E-08 | | 2.159 | | 182 |
| INTERFERON_GAMMA_RESPONSE | | 1.877E-08 | | 2.211 | | 160 |
| OXIDATIVE_PHOSPHORYLATION | | 1.100E-07 | | 2.071 | | 173 |
| HYPOXIA | | 2.258E-07 | | -2.019 | | 176 |
| MTORC1_SIGNALING | | 3.310E-07 | | 2.035 | | 178 |
| COMPLEMENT | | 1.395E-05 | | 1.936 | | 156 |
| UV_RESPONSE_DN | | 1.471E-05 | | -1.935 | | 136 |
| DNA_REPAIR | | 1.359E-04 | | 1.853 | | 132 |
| MYOGENESIS | | 2.445E-04 | | -1.703 | | 178 |
| MYC_TARGETS_V2 | | 6.057E-04 | | 1.948 | | 52 |
| EPITHELIAL_MESENCHYMAL_TRANSITION | | 1.285E-03 | | -1.591 | | 182 |
| UNFOLDED_PROTEIN_RESPONSE | | 1.285E-03 | | 1.728 | | 105 |
| ALLOGRAFT_REJECTION | | 3.447E-03 | | 1.565 | | 151 |
| APOPTOSIS | | 1.027E-02 | | 1.497 | | 144 |
| CHOLESTEROL_HOMEOSTASIS | | 1.027E-02 | | 1.656 | | 65 |
| MITOTIC_SPINDLE | | 1.027E-02 | | -1.414 | | 194 |
| COAGULATION | | 1.125E-02 | | 1.570 | | 97 |
| ANGIOGENESIS | | 1.246E-02 | | -1.767 | | 31 |
| TNFA_SIGNALING_VIA_NFKB | | 1.246E-02 | | -1.403 | | 185 |
| WNT_BETA_CATENIN_SIGNALING | | 1.572E-02 | | -1.703 | | 36 |
| G2M_CHECKPOINT | | 1.973E-02 | | 1.404 | | 186 |
| PROTEIN_SECRETION | | 3.462E-02 | | 1.447 | | 87 |
| UV_RESPONSE_UP | | 3.462E-02 | | 1.400 | | 130 |
| HEDGEHOG_SIGNALING | | 3.519E-02 | | -1.580 | | 32 |
| INFLAMMATORY_RESPONSE | | 3.519E-02 | | 1.361 | | 170 |
| TGF_BETA_SIGNALING | | 4.079E-02 | | -1.491 | | 52 |
| XENOBIOTIC_METABOLISM | | 4.473E-02 | | 1.323 | | 144 |
| GLYCOLYSIS | | 4.536E-02 | | -1.341 | | 175 |
| ESTROGEN_RESPONSE_EARLY | | 4.707E-02 | | -1.294 | | 172 |

**Table S5. Overlapping differentially expressed genes between the laminar shear stress vs static and DMM-PBS vs sham comparisons.** Only overlapping genes with an absolute log2 fold change greater than log2(1.5) in both comparisons are shown.

|  | **Laminar flow shear** | | **DMM-PBS vs sham** | |  |
| --- | --- | --- | --- | --- | --- |
| **Gene** | **Log2FC** | **padj** | **Log2FC** | **padj** | **cluster** |
| Cryab | 5.398 | 4.666E-42 | 1.176 | 1.012E-03 | C1 |
| Serpine1 | 1.019 | 5.250E-14 | 0.704 | 1.356E-02 | C1 |
| Il4ra | 1.018 | 2.763E-11 | 0.761 | 3.541E-05 | C1 |
| Akap12 | 1.189 | 8.812E-11 | 0.704 | 1.943E-02 | C1 |
| Col4a1 | 1.063 | 3.252E-10 | 0.780 | 4.197E-02 | C1 |
| Fstl3 | 0.921 | 6.236E-10 | 0.702 | 2.639E-02 | C1 |
| Adam12 | 3.197 | 6.460E-10 | 1.085 | 3.464E-02 | C1 |
| Insig1 | 1.006 | 6.552E-10 | 0.733 | 1.419E-04 | C1 |
| Inhba | 1.099 | 8.572E-10 | 0.942 | 8.810E-05 | C1 |
| Emp1 | 0.638 | 6.153E-08 | 0.657 | 3.742E-04 | C1 |
| Sema7a | 1.316 | 4.236E-06 | 0.714 | 8.810E-05 | C1 |
| Slfn5 | 0.811 | 9.222E-06 | 0.774 | 9.374E-03 | C1 |
| Bdkrb2 | 2.482 | 6.260E-05 | 0.864 | 6.490E-03 | C1 |
| Pdlim4 | 0.661 | 1.144E-03 | 0.602 | 1.333E-06 | C1 |
| Sox17 | 1.499 | 4.969E-03 | 1.432 | 1.388E-02 | C1 |
| Tgfbi | 2.010 | 7.666E-03 | 0.774 | 8.412E-04 | C1 |
| Kdr | 0.687 | 8.658E-03 | 0.686 | 3.136E-02 | C1 |
| Mmp3 | 1.482 | 4.477E-02 | 0.625 | 1.483E-02 | C1 |
| Fgfr3 | 2.893 | 1.901E-06 | -0.626 | 3.302E-04 | C2 |
| Gnaz | 1.378 | 2.539E-05 | -1.412 | 9.734E-03 | C2 |
| Gp6 | 1.953 | 2.749E-02 | -2.195 | 4.085E-02 | C2 |
| Ddx11 | -0.994 | 1.117E-03 | -0.590 | 2.442E-02 | C3 |
| Prim1 | -1.363 | 1.607E-03 | -0.668 | 8.148E-03 | C3 |
| Angpt2 | -2.919 | 2.625E-36 | 1.003 | 3.260E-02 | C4 |
| Arl4c | -1.758 | 1.503E-15 | 0.847 | 1.502E-05 | C4 |
| Dhcr24 | -1.117 | 4.833E-13 | 0.640 | 6.564E-03 | C4 |
| Nfatc2 | -1.947 | 6.912E-12 | 0.779 | 2.033E-02 | C4 |
| Itprip | -1.145 | 3.716E-11 | 0.676 | 9.633E-12 | C4 |
| Epha2 | -0.800 | 1.815E-10 | 0.728 | 2.026E-12 | C4 |
| Csrnp1 | -1.430 | 8.810E-10 | 0.813 | 2.471E-08 | C4 |
| Dll4 | -2.230 | 9.515E-08 | 1.434 | 9.968E-04 | C4 |
| Lamb1 | -0.601 | 3.046E-07 | 1.122 | 4.689E-02 | C4 |
| Tm4sf1 | -0.813 | 6.828E-07 | 0.649 | 5.121E-04 | C4 |
| Nr4a3 | -4.314 | 1.112E-06 | 0.760 | 3.742E-02 | C4 |
| Arc | -2.597 | 1.188E-05 | 1.048 | 3.126E-02 | C4 |
| Ccbe1 | -1.526 | 3.465E-05 | 1.607 | 1.774E-03 | C4 |
| Dock4 | -0.610 | 3.671E-05 | 0.791 | 8.864E-03 | C4 |
| Adam19 | -1.338 | 2.618E-04 | 0.921 | 1.685E-06 | C4 |
| Oas2 | -2.387 | 1.361E-03 | 1.058 | 1.810E-02 | C4 |
| Ier3 | -0.917 | 1.816E-03 | 0.671 | 3.751E-04 | C4 |
| F11r | -0.699 | 3.166E-03 | 0.728 | 3.228E-02 | C4 |
| Slc7a8 | -1.371 | 6.746E-03 | 1.279 | 2.624E-03 | C4 |
| Prune2 | -0.642 | 7.026E-03 | 0.952 | 8.894E-03 | C4 |
| Egr2 | -2.598 | 1.109E-02 | 1.208 | 3.742E-04 | C4 |
| Fosb | -3.730 | 1.761E-02 | 2.315 | 2.042E-03 | C4 |
| C3ar1 | -2.522 | 2.514E-02 | 1.073 | 1.682E-02 | C4 |

**Table S6. Hallmark pathways significantly enriched in opposite directions after DMM and pMPC treatment.** Selection criteria: BH-adjusted P < 0.05 in both comparisons and normalized enrichment scores (NES) with opposite signs.

| **Hallmark pathway** | **DMM-PBS vs sham NES** | **DMM-PBS vs sham adjusted P** | **DMM-pMPC vs DMM-PBS NES** | **DMM-pMPC vs DMM-PBS adjusted P** | **DMM leading-edge genes (n)** | **pMPC leading-edge genes (n)** | **Shared leading-edge genes (n)** | **Representative shared leading-edge genes (top 8)** |
| --- | --- | --- | --- | --- | --- | --- | --- | --- |
| Angiogenesis | 2.317 | 5.136E-07 | -1.767 | 1.246E-02 | 17 | 13 | 8 | Jag1, Lum, Col5a2, Stc1, Itgav, Kcnj8, Slco2a1, Msx1 |
| DNA repair | -1.676 | 5.510E-04 | 1.853 | 1.359E-04 | 43 | 52 | 24 | Ncbp2, Nme4, Rfc2, Gtf2a2, Polr1c, Pold1, Rbx1, Srsf6 |
| E2F targets | -2.660 | 7.567E-17 | 2.159 | 1.877E-08 | 111 | 130 | 84 | Gins4, Cks1b, Rfc2, Orc6, Pold1, Luc7l3, Mcm4, Pnn |
| Epithelial–mesenchymal transition | 2.804 | 1.227E-24 | -1.591 | 1.285E-03 | 90 | 76 | 29 | Nid2, Lum, Gpx7, Col6a2, Matn2, Qsox1, Loxl2, Col5a1 |
| Estrogen response early | 1.896 | 3.812E-06 | -1.294 | 4.707E-02 | 64 | 38 | 13 | Jak2, Foxc1, Rara, Aqp3, Nbl1, Bhlhe40, Kcnk5, Gfra1 |
| G2/M checkpoint | -1.454 | 2.386E-03 | 1.404 | 1.973E-02 | 103 | 100 | 72 | Cks1b, Orc6, Cdc25b, Mcm3, Pole, Snrpd1, Hmgb3, Mad2l1 |
| Glycolysis | 1.841 | 1.979E-05 | -1.341 | 4.536E-02 | 57 | 40 | 16 | Ier3, Qsox1, Gpc4, Hs6st2, Vldlr, Sox9, Slc16a3, Col5a1 |
| Hypoxia | 2.251 | 1.077E-10 | -2.019 | 2.258E-07 | 76 | 71 | 23 | Ier3, Cavin3, Vldlr, Gpc4, Dusp1, Col5a1, Ccn1, Sdc3 |
| Myogenesis | 2.457 | 1.471E-14 | -1.703 | 2.445E-04 | 85 | 52 | 11 | Wwtr1, Col15a1, Myl3, Bdkrb2, Col6a2, Kifc3, Bhlhe40, Sparc |
| TGF-β signalling | 2.104 | 9.730E-06 | -1.491 | 4.079E-02 | 26 | 21 | 9 | Wwtr1, Smad6, Junb, Eng, Acvr1, Ppm1a, Klf10, Trim33 |
| TNFα signalling via NF-κB | 2.837 | 3.583E-26 | -1.403 | 1.246E-02 | 103 | 54 | 25 | Il1b, Klf2, Jag1, Ier3, Ier2, Cebpb, Plpp3, Dusp1 |
| UV response down | 1.860 | 2.857E-05 | -1.935 | 1.471E-05 | 41 | 49 | 14 | Vldlr, Plpp3, Dusp1, Col5a2, Col11a1, Atp2b1, Abcc1, Ddah1 |
